# Cysteine and Glycine Rich Protein 2 is a copper-binding regulator of myoblast proliferation and skeletal muscle regeneration

**DOI:** 10.64898/2026.12.09.772687

**Authors:** Jaime Carrazco-Carrillo, Anand Parikh, Monserrat Olea-Flores, Arpie Bakhshian, David C. Klein, Antonio Rivera, Natalie O’Neill, Lorena Novoa-Aponte, Anthony N. Imbalzano, Antonio Lanzirotti, Juan G. Navea, Crysten Blaby-Haas, Sarah J. Hainer, Teresita Padilla-Benavides

## Abstract

Copper (Cu) is essential for skeletal muscle development, yet the mechanisms linking Cu availability to transcriptional regulation during myogenesis remain incompletely understood. Here, we identify cysteine- and glycine-rich protein 2 (CSRP2), a LIM-domain protein, as a high-affinity Cu-binding protein that binds gene regulatory sequences and regulates myoblast proliferation and differentiation. Recombinant human CSRP2 bound up to four Cu ions per monomer, with sub-femtomolar affinity for Cu^+^, and exhibited increased resistance to proteolysis upon metal binding. In murine primary myoblasts, mCSRP2 was predominantly nuclear and more abundant during proliferation than differentiation. CRISPR/Cas9-mediated *mCsrp2* deletion accelerated cell cycle progression, increased proliferation, impaired cell cycle withdrawal, and disrupted myotube formation. *mCsrp2*-deficient myoblasts also accumulated elevated intracellular Cu. Genome-wide CUT&RUN analyses revealed extensive mCSRP2 chromatin occupancy during proliferation, with Cu supplementation increasing the number of detected binding sites and altering its association with cell cycle, metabolic, and signaling pathways. Integration with RNA sequencing identified mCSRP2-associated promoters of genes involved in mitochondrial function, protein synthesis, and cellular regulation. During differentiation, mCSRP2 chromatin occupancy decreased substantially, whereas *mCsrp2* deletion attenuated amino acid transport, one-carbon metabolism, and integrated stress response programs, accompanied by reduced inferred activities of ATF4, TEAD1, and MEF2A. Finally, mCSRP2 exhibited prominent nuclear-associated localization in regenerating myofibers following cardiotoxin injury. Together, these findings identify CSRP2 as a Cu binding, chromatin-associated regulator that contributes to stage-dependent transcriptional and metabolic programs during skeletal myogenesis.

## INTRODUCTION

Balanced copper (Cu) levels are essential for maintaining cellular function, as both overload and deficiency can result in disease (1, 2). Excess Cu induces oxidative stress through reactive oxygen species (ROS) generated by Haber-Weiss and Fenton-like reactions (3), damaging DNA, [Fe-S] cluster proteins, and other cellular components (4). Misregulated Cu disrupts Fe-S cluster biogenesis in mitochondria, interfering with key proteins like ISCA1, ISCA2, and GLRX5, which can impair mitochondrial function and block the maturation of [4Fe-4S] proteins (5). Furthermore, Cu can easily displace other metals from metalloproteins, exacerbating toxicity (6). Cu is also a trace element critical for a variety of biological processes mediated by Cu-dependent enzymes (7, 8). These include cytochrome *c* oxidase (COX) for aerobic respiration, lysyl oxidases (LOXs) for collagen and elastin maturation, tyrosinase for melanin formation, and pathways regulating autophagy (9–15). Cu plays key roles in transcriptional regulation, catecholamine synthesis, modification of neuro-hypophyseal peptide hormones, redox homeostasis via superoxide dismutases (SOD1 and SOD3), and systemic iron mobilization through ceruloplasmin (CP) (16–26). A growing number of studies highlight emerging roles for Cu in tissue and organ development, including the formation of muscle, intestine, and brain. Thus, loss of Cu homeostasis, whether leading to deficiency or toxicity, leads to the development of diverse pathologies, with Menkes and Wilson’s diseases being the most common in humans (1, 27–34).

The recent discovery of Cu-dependent cell death, termed cuproptosis, introduces a new perspective on the cellular roles of Cu. In cuproptosis, Cu binds to lipoylated proteins of the TCA cycle, causing protein aggregation, Fe-S cluster loss, proteotoxic stress, and ultimately cell death (35). To counteract such effects, cells employ a finely tuned system of Cu binding proteins (Cu-BPs), transcription regulators, and transporters to maintain intracellular Cu homeostasis and compartmentalization (1, 2, 6, 8, 18, 36, 37). Despite advances in understanding Cu homeostasis, the involvement of Cu binding transcription factors (Cu-TFs) in regulating gene expression remains poorly characterized. Notable examples include specificity protein 1 (SP1), antioxidant 1 copper chaperone (ATOX1), metal regulatory transcription factor 1 (MTF1), and cysteine rich intestinal protein 2 (CRIP2) (16, 17, 38–43).

We propose that Cu regulates a novel network of Cu-BPs, which regulates mammalian cell development at the transcriptional level. To test this, we have utilized a cultured model of primary myoblasts derived from mouse satellite cells and an *in vivo* model for skeletal muscle regeneration. These systems are excellent tools to elucidate the role of Cu in transcription because muscle cells have an intrinsically high Cu demand for energy production, and because prior work has characterized the lineage specific transcription regulators and chromatin remodelers essential for proliferation and differentiation. Our group has shown that during myogenesis, Cu functions well beyond its established roles in mitochondrial activity and energy production. We have identified the transcription factors MTF1 and CRIP2 as essential Cu-dependent regulators of myogenic progression, revealing a previously unappreciated layer of Cu-mediated control over muscle cell fate (15–17).

Using our well-established synchrotron-based metalloproteomic approach (15, 17, 44) and identified the murine cysteine and glycine rich protein 2 (mCSRP2) as a novel transcriptional regulator in proliferating primary myoblasts. CSRP2, encoded by the *CSRP2* gene, was initially described as a 21 kDa, 193 amino acids LIM domain protein with zinc (Zn)-binding capacity (45). LIM domains are Zn finger regions that coordinate two Zn atoms linked by a short and flexible sequence of amino acids (46). Within the LIM-only class, the CSRP family including CSRP1, CSRP2, and CSRP3, stands out as a category of proteins with significant roles in the development of muscular tissues. In particular, mCSRP2 has been linked to muscle development, mainly in the cardiovascular system during early murine development (47). mCSRP2 expression diminishes in the ventricular region of the heart as gestation progresses but remains elevated in the vascular system (47). In adult mice, mCSRP2 is primarily expressed in vascular smooth muscle cells, with a preference for arterial over venous tissue, where it is localized to both nuclear and cytoplasmic compartments and is essential for vascular smooth muscle development and differentiation (47). Analysis of the *mCsrp2* promoter identified multiple regulatory elements relevant to skeletal muscle differentiation, including MEF2BL, Sp1, AP-2, and GATA, and E box and CCAC box motifs. Notably the promoter lacks a CArG box crucial for the regulation of vascular smooth muscle genes (48). In cardiomyocytes, the Zn fingers of CSRP2 interact with BRG1, a subunit of the SWI/SNF chromatin remodeler complex, facilitating serum response factor (SRF) recruitment and chromatin remodeling associated with smooth muscle gene expression (49).

An unbiased metalloproteomic analysis using X-ray fluorescence (XRF) identified mCSRP2 in a Cu-enriched fraction, and subsequent sequence analysis suggested its potential to bind Cu. To explore its relevance to skeletal muscle development, we examined its expression and subcellular distribution in murine primary myoblasts. mCSRP2 was detected in both the cytosol and nucleus of proliferating and differentiating myoblasts, with expression levels decreasing upon induction of differentiation. Based on its potential Cu-binding properties, expression profile, and subcellular distribution, we hypothesized that mCSRP2 functions as a Cu-responsive regulator of myoblast proliferation and differentiation. Supporting its identification as a cuproprotein, biochemical characterization of recombinant human CSRP2 (hsCSRP2) confirmed high-affinity Cu binding, with a stoichiometry of 2-4 Cu ions per monomer. CRISPR/Cas9-mediated deletion of *mCsrp2* in primary myoblasts increased cell proliferation and disrupted differentiation. Cu homeostasis was altered in *mCsrp2*-deficient myoblasts, as atomic absorption spectroscopy (AAS) showed elevated Cu levels. Transcriptomic analyses identified changes in genes related to cell cycle progression, ribosomal proteins, oxidative phosphorylation, and diverse signaling pathways related to myogenesis. CUT&RUN analyses revealed Cu-responsive mCSRP2 binding to gene promoters in proliferating myoblasts, particularly those regulating cell cycle progression. Integrative analyses of CUT&RUN and RNA-seq datasets confirmed a central role for mCSRP2 in regulating genes required for cell division and metabolic pathways. Importantly, mCSRP2 was detected in the nuclei of regenerating myofibers in a murine model of skeletal muscle differentiation. These findings position mCSRP2 as a Cu-responsive transcriptional regulator required for cell cycle control and potentially regeneration in skeletal muscle, advancing our understanding of the intersection between Cu homeostasis and skeletal muscle biology.

## MATERIALS AND METHODS

### Cell culture

Murine primary myoblasts (10MU-033; iXCells Biotechnologies) were cultured on plates coated with 0.01% Matrigel (354234; Corning, Inc.). Proliferating myoblasts were maintained in a growth medium consisting of a 1:1 v/v mixture of DMEM and F-12 (11039-021; Life Technologies), supplemented with 20% fetal bovine serum (16140071; Life Technologies), 25 ng/ml basic fibroblast growth factor (4114-TC; R&D Systems, Inc.), and 1% antibiotics (penicillin G/streptomycin, 151-40-122; Gibco). Cells were incubated in a humidified atmosphere at 37°C with 5% CO_2_. Differentiation of myoblasts was induced by switching to differentiation medium containing DMEM (11965-092; Life Technologies), 2% horse serum (16050122; Life Technologies), 1% antibiotics, and optionally supplemented with an Insulin/Transferrin/Selenium mixture (51300-044; Gibco). Cu supplementation was performed as previously described (15–17, 43, 50). For proliferating myoblasts, cells were treated with 100 µM CuSO_4_ or 100 µM tetraethylenepentamine (TEPA) for 48 h. For differentiating myoblasts, 30 µM CuSO₄ or 30 µM TEPA was used, and the cells were collected after 24 h of induction. Specific culture conditions for proliferating and differentiating cells are detailed in figure legends.

HEK293T and BOSC23 cells (ATCC, Manassas, VA, USA) were used for lentiviral and retroviral particle production, respectively. HEK293T cells were maintained in DMEM supplemented with 10% fetal bovine serum (FBS) and 1% penicillin-streptomycin at 37°C in a humidified atmosphere containing 5% CO_2_. BOSC23 packaging cells were maintained under selection in GPT medium consisting of high-glucose DMEM without glutamine (11960077, Gibco), 10% fetal calf serum (FCS), xanthine sodium salt (6.25 mg/mL stock, diluted 1:25; X2001, Sigma-Aldrich), HAT supplement (21060017, Gibco; final concentrations of 100 µM hypoxanthine, 0.4 µM aminopterin, and 16 µM thymidine), 1% mycophenolic acid (MPA; 475913, Sigma-Aldrich), and 1% L-glutamine (0.2 M stock; A2916801, Gibco). For retroviral particle production, BOSC23 cells were maintained in DMEM supplemented with 10% FBS, 1% penicillin-streptomycin, and 1% L-glutamine (0.2 M stock).

### Plasmids construction

To produce recombinant hsCSRP2 protein, human mRNA was isolated from HEK293 cells and used as a template to amplify and clone the gene into the pPRIBA1 vector (IBA Lifesciences), which incorporates a C-terminal streptavidin (Strep) tag sequence for purification. The primers utilized for this process are listed in **Supp. Table 1.**

To knockout (KO) the *mCSRP2* gene in murine primary myoblasts, a CRISPR/Cas9 plasmid was constructed using two custom-designed single-guide RNAs (sgRNAs) targeting the intron/exon junctions of exons 2 and 3 of the *CSRP2* murine gene (Reference: ENSMUSG00000006356; **Supp. Table 1**). Each sgRNA contained a 20-nucleotide sequence complementary to the target site, positioned upstream of a 5’-NGG protospacer-adjacent motif (PAM) in the targeted intron. Specificity was confirmed by a genome-wide search to minimize off-target effects. CRISPR/Cas9 lentiviral constructs were generated following the lentiCRISPRv2 oligo cloning protocol (51). Briefly, sense and antisense oligonucleotides (Integrated DNA Technologies, IDT) were annealed and phosphorylated to form double-stranded oligos. These oligos were subsequently cloned into the BsmBI sites downstream of the human U6 promoter in the lentiCRISPRv2 plasmid (developed by Dr. F. Zhang (51, 52); Addgene plasmid #52961, Cambridge, MA, USA). As a null KO control, an empty vector (EV) encoding Cas9 but lacking sgRNA was employed.

### Virus production, and transduction of primary myoblasts

To generate lentiviral particles, 5×10^6^ HEK293T cells were plated in 10 cm dishes and processed as previously described (16, 17, 43, 53). The following day, the cells were transfected with 15 µg of the *mCSRP2* sgRNA-containing CRISPR/Cas9 vector, along with the packaging plasmids pLP1 (15 µg), pLP2 (6 µg), and pVSV-G (3 µg). Transfections were performed using Lipofectamine 2000 (Invitrogen), following the manufacturer’s protocol. The media was replaced the next day with 10 ml of fresh DMEM supplemented with 10% FBS. Viral supernatants were harvested at 24 h and 48 h post-transfection, and the collected supernatants were filtered through a 0.22 µm syringe filter (Millipore). For transduction, primary myoblasts were infected with 5 ml of the filtered lentiviral supernatant containing 8 μg/ml polybrene (Sigma), applied to 2×10^6^ cells, as previously described (15–17). After overnight incubation, infected cells were selected in growth media containing 2 μg/ml puromycin (Invitrogen). Stable myoblast lines were subsequently maintained in growth media supplemented with 1 μg/ml puromycin.

### Metalloproteomic analyses

Analysis of cuproproteins in proliferating murine myoblasts was conducted using two-dimensional grazing-exit X-ray fluorescence (2D-GE/XRF) coupled with liquid chromatography-mass spectrometry (LC-MS/MS), as previously described (15, 17, 44, 54). In brief, 100 μg of whole cell protein extract from primary myoblasts stimulated to differentiate in the presence or absence of insulin or Cu was collected 24 h post-stimulation. Proteins were resolved on 10% native polyacrylamide gels to preserve the metal cofactors bound to the proteins. Gels were then transferred to PVDF membranes and analyzed using synchrotron micro-XRF at the GSECARS beamline 13-ID-E of the Advanced Photon Source (APS), Argonne National Laboratory (Illinois, USA), as described previously (15, 17). For the XRF analysis, the incident X-ray beam energy was tuned to 10.2 keV, and the beam was focused to a spot size of approximately 150 × 200 μm using rhodium-coated silicon mirrors in a Kirkpatrick-Baez geometry [178]. Energy-dispersive X-ray fluorescence spectra were collected in mapping mode (20 μm × 70 μm maps) using a four-element silicon drift detector (Vortex ME4, SII NanoTechnology). The beam was raster-scanned in continuous mode, producing maps with a 250 μm pixel size and an accumulation time of 80 ms per pixel. Total Cu Kα fluorescence intensity maps were generated and normalized to incident flux using the GSECARS Larch software (55).

After mapping, the PVDF membranes were marked along the blot periphery, and the micro-XRF maps were overlaid onto the membranes. Bands corresponding to Cu signals were excised for tryptic digestion and analyzed via LC-MS/MS at the Proteomics and Mass Spectrometry Facility of the University of Massachusetts Chan Medical School. The resulting data were analyzed using Scaffold 3.5.1 software from Proteome Software Inc.

### Phylogenetic analyses of the CSRP family

CSRP-like sequences were identified with a sequence similarity network (56, 57) using human CSRP2 as the seed (**Supp. Table 2**). To more accurately differentiate CSRP-like and CRIP-like sequences and select sequences for the final phylogenetic tree, iterative phylogenetic reconstruction and reciprocal best blast analysis was also used. Domain identification was performed with InterPro scan (58). For phylogenetic reconstruction, sequences were aligned with MAFFT on XSEDE (59) using CIPRES (60) and analyzed with IQ-Tree (61–63) with ultrafast bootstrap (1000 replicates). Consensus trees were visualized and annotated with iTOL (64). Data files are available in **Supp. Table 2**. The AlphaFold structure of hsCRSP2 (AF-Q16527-F1) was downloaded from the AlphaFold database (65, 66) and visualized and annotated with ChimeraX (67).

### Antibodies

The primary rabbit anti-CSRP2, -strep-tag, and -vinculin antibodies were obtained from ABclonal (A9038, AE066, and A2752, respectively; Woburn, MA, USA). Hybridoma supernatants against Pax7 (deposited by A. Kawakami), myosin heavy chain (MF20, deposited by D. A. Fischman) and myogenin (F5D, deposited by W. E. Wright) were obtained from the Developmental Studies Hybridoma Bank (The University of Iowa, Iowa City, IA, USA). The secondary antibodies used were goat anti-rabbit and -mouse coupled to HRP and the fluorescent goat anti-rabbit Alexa-488 (31460, 31430 and A11001, respectively; Thermo Fisher Scientific).

### Protein expression and purification

The pPRIBA plasmid encoding human hsCSRP2 was transformed into *Escherichia coli* BL21 (DE3) competent cells. Protein expression was carried out using the autoinducing media protocol (68). Purification of hsCSRP2 was performed using Strep-Tactin resin (2-12-01-025; IBA) following the manufacturer’s instructions for isolating soluble cuproproteins. Purified proteins were stored at -20°C in a buffer containing 10% glycerol, 100 mM Tris (pH 8), and 150 mM NaCl. Protein concentrations were determined using the Bradford assay (69), and molar concentrations were calculated under the assumption of protein purity, using a molecular weight (MW) of 22,500 Da. To remove any bound metal, purified proteins were treated with metal chelators as previously described (16, 17, 70–72). Specifically, proteins were incubated for 45 min at room temperature with 0.5 mM EDTA and 0.5 mM tetrathiomolybdate, followed by buffer exchange using 10 kDa cut-off Centricons (UFC801096; Millipore Sigma) to remove chelators. The final purity of all protein preparations was approximately 95%, as verified by Coomassie Brilliant Blue staining of SDS-PAGE and western blot.

### Western blot analysis

Primary myoblasts, both proliferating and differentiating, were lysed in RIPA buffer (10 mM piperazine-N,N-bis(2-ethanesulfonic acid) [pH 7.4], 150 mM NaCl, 2 mM ethylenediamine tetraacetic acid [EDTA], 1% Triton X-100, 0.5% sodium deoxycholate, and 10% glycerol), supplemented with a Complete Protease Inhibitor Cocktail (Thermo Fisher Scientific). The lysates were subjected to sonication for 6 min using a Bioruptor UCD-200 (Diagenode, Denville, NJ) in 30-second on-off cycles at mild intensity. Protein concentrations were determined by the Bradford method (69). A total of 20 µg of protein was separated on 10% SDS-PAGE gels and transferred to PVDF membranes. Membranes were incubated overnight at 4°C with primary antibodies diluted 1:1000 in appropriate blocking buffer, followed by a 2 h incubation with species-specific HRP-conjugated secondary antibodies. Detection was performed using enhanced chemiluminescence (ECL; Tanon, AbClonal Technologies). Protein band intensities were quantified using ImageJ software (v1.8; National Institutes of Health (73)).

### Stoichiometry of Metal Binding to hsCSRP2

Stoichiometric determinations of Cu- and Zn-bound to hsCSRP2 were carried out by at least triplicate measurements of metals for each independent biological replicate, using atomic absorption spectroscopy (AAS) with graphite furnace (GF-AAS; PerkinElmer, PinAAcle 900T) and Cu and Zn hollow cathode lamps as radiation source. This technique enables elemental analysis at ultra-trace elemental levels (<1 ppm)]in low-volume samples, allowing some dilution without compromising detection, thanks to the low detection limit of the method (15–17, 74, 75). Before metal quantification, a known mass of protein was digested in concentrated HNO_3_ (15–17, 74). To prevent contamination during metal analysis, all reagents for sample treatment and standard preparation were of analytical grade and all water used during analysis was ultra-trace elemental analysis grade (Fisher Scientific). All analytical glassware and materials were thoroughly cleaned and acid washed in 5% analytical grade HCl or HNO_3_ for 24 h. Finally, an ultra-clean graphite furnace was used for all analyses. Trace metal grade solutions of Cu and Zn (1000 mg L-1; Sigma-Aldrich) were diluted to obtain working standards and determine the dynamic range of the quantification method. The limit of detection (LOD) for Cu and Zn, calculated as three times the standard deviation (3σ), were 0.01 ppb and 0.05 ppb, respectively. The limits of linearity (LOL) were measured at 160 ppb for Cu and 8 ppb for Zn, consistent with previously reported dynamic ranges (15–17). All metal contents were normalized to the initial protein mass of each sample.

### Limited proteolysis analyses

Dry trypsin reagent was first equilibrated to room temperature to prevent condensation. A 1 mg/ml stock solution of trypsin was prepared in ddH_2_O and maintained on ice. Serial dilutions of the stock solution (see below) were prepared in ddH_2_O and stored on ice for subsequent use. For sample preparation, the protein was thawed on ice, with 20 µg of protein allocated per reaction. A fresh buffer solution containing 1 M Tris (pH 8.5) and 100 mM ascorbic acid was prepared for each experiment and replaced every two h to prevent oxidation of the ascorbic acid. The buffer was maintained on ice. Stock solutions of 100 mM CuSO_4_ and ZnSO_4_ were diluted to 1 mM working stocks. Based on the four predicted metal binding domains of CSRP2, the experiment was designed with a 1:4 protein-to-metal ratio. The assay tested proteolytic activity across a gradient of trypsin concentrations under Apo (metal-free), +Cu, and +Zn conditions. The protease-to-protein ratios used were as follows: Control: No trypsin; Low protease levels: 1:5000, 1:1000, 1:500; High protease levels: 1:100, 1:50, 1:10. Reactions were assembled on ice with a total volume of 25 µL. Each reaction included ddH_2_O to adjust the final volume, 2.5 µL of the freshly prepared buffer (100 mM Tris, 10 mM ascorbic acid), and 4 µL of metal solution from the 1 mM stock. Protein (20 µg per reaction) was added as 2.1 µL of a 9.5 µg/µL stock (quantified via the Bradford assay (69)). Finally, the appropriate amount of trypsin was added for each gradient condition. Reactions were thoroughly mixed by flicking the tubes five times and incubated on ice for 1 h. Following incubation, reactions were quenched by adding 8 µL of 4× SDS loading buffer, and the samples were boiled for 5 min. The quenched reactions were immediately loaded onto 12% SDS-PAGE gels and electrophoresed at 85 V for approximately 2.5 h. Gels were stained with Coomassie Brilliant Blue for band visualization. The extent of protein degradation was quantified using ImageJ software (v1.8; National Institutes of Health (73)), providing a measure of trypsin activity under different metal binding and protease concentration conditions.

### Cu^+^ binding affinity determination for purified hsCSRP2

Purified hsCSRP2 protein was reduced using the Pierce™ Immobilized TCEP Disulfide Reducing Gel (ThermoFisher). The reducing gel was completely removed immediately before starting the competition reactions. Cu^+^ binding affinity determinations were calculated from the equilibrium between CSRP2, Cu^+^, and the high-affinity competing ligand BCS ([Cu+(BCS)_2_]^3-^ β_2_’ formation constant 10^20.8^ M^-2^, ε_483_ nm 13000 M^-1^ cm^-1^) as previously described (17, 76, 77). Competition reactions, containing 10 μM Cu^+^, 25 μM BCS in buffer (25 mM HEPES pH 8, 150 mM NaCl, 10 mM ascorbic acid) were titrated with 1-10 μM purified hsCSRP2, and incubated for 5 min at room temperature. The excess ascorbate in the buffer facilitated the in-situ generation of Cu⁺ from CuSO_4_. Absorption spectrum was recorded from 400 to 800 nm and corrected for background at 700 nm. the absorbance values at 483 nm used for calculations. The experimental data were fitted to (1) the equilibrium equation and (2) for the competition reaction (17, 78), where M is the metal, L is the competing ligand, and P corresponds to the protein concentration multiplied by the number of Cu⁺ binding sites in the protein. In Eq. (2), the fitted parameter K_D_β’_2_ corresponds to the product of the protein metal dissociation constant (K_D_) and the conditional formation constant of the competing ligand (β’_2_). The reported errors are asymptotic standard errors provided by the fitting software KaleidaGraph version 5.0 (Synergy).

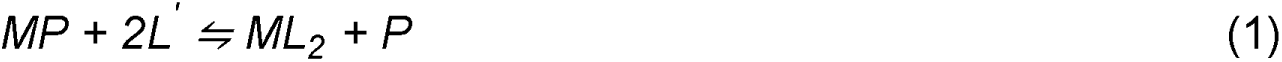

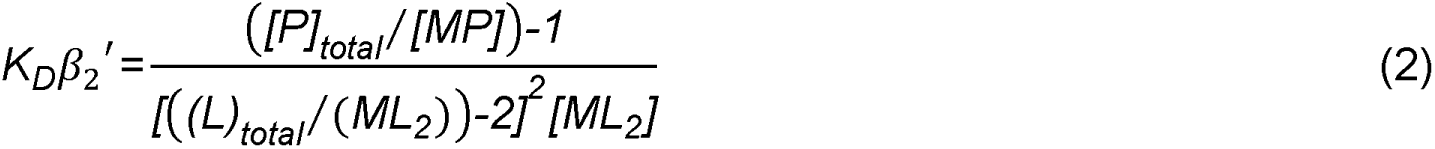

### Immunohistochemistry and fusion index determination

Proliferating and differentiating primary myoblasts were seeded in 48-well plates, fixed overnight at 4°C with 10% formalin in PBS, and permeabilized for 20 min at room temperature with 0.2% Triton X-100 in PBS. Immunohistochemistry (IHC) was performed to detect Pax7, myogenin, and myosin heavy chain using hybridoma supernatants specific to these antigens and the Universal ABC Kit. The IHC reaction was developed using the Vectastain Elite ABC HRP Kit (Vector Laboratories), following the manufacturer’s instructions. Imaging was carried out with a 20X objective using an Echo Rebel microscope (Echo, San Diego, CA). The fusion index was calculated based on three independent biological replicates, determined as the ratio of the number of myocyte nuclei with two or more nuclei to the total number of nuclei. Image analysis was performed using ImageJ software v.1.8 (National Institutes of Health (73)).

### Immunofluorescence and confocal microscopy

Primary myoblasts were cultured on CellView Advanced TC culture dishes (Grenier Bio-One, Monroe, NC, USA). Myoblasts under proliferation conditions were harvested 48 h after seeding, while differentiating cells were fixed 24 h following the induction of differentiation. Cells were fixed in 10% formalin, permeabilized with PBT buffer (PBS containing 0.5% Triton X-100), and blocked with 5% horse serum in PBT for 1 h at room temperature. The samples were then incubated overnight at 4°C with a rabbit anti-CSRP2 antibody (1:100 dilution) in blocking solution. After three 10-min washes with PBT at room temperature, the cells were incubated for 2 h at room temperature with secondary fluorescent antibodies (1:100; Thermo Fisher Scientific) in blocking solution. Nuclei were stained with DAPI for 30 min, and samples were mounted using VectaShield solution (Vector Laboratories, Newark, CA). Imaging was performed with a Leica SP8 confocal microscope using a 63× water immersion objective lens. Image analysis was conducted using the Leica Application Suite X software (Leica Microsystems Inc).

### Cell proliferation assays

Wild-type and empty vector control cells, as well as mCSRP2 KO primary myoblasts, were initially seeded at a density of 1×10^4^ cells/cm^2^ in proliferation media supplemented or not with 100 µM CuSO_4_. Cells were counted after 24, 48, 72, and 96 h of plating. The cells were trypsinized and washed with PBS and subsequently counted using a Spectrum Cellometer from Nexcelcom Biosciences (Lawrence, MA).

### Cell cycle assay

Proliferating myoblasts were seeded at 1×10^4^ cells/cm^2^ and incubated for 48 h at 37°C with 5% CO_2_. Cells were arrested in mitosis using 500 nM nocodazole for 16 h and released by removing media, washing with PBS, and adding new media with 20% fetal bovine serum, 25 ng/ml fibroblast growth factor (FGF), and 1% penicillin-streptomycin. Differentiating myoblasts were seeded at 8×10^4^ cells/cm^2^. Cells were incubated for 24 h to reach 90-100% confluency, and differentiation was induced with media supplemented with insulin. Differentiating normal myoblasts exit the cell cycle upon receiving differentiation stimuli and remain in G0/G1, therefore no nocodazole was used to arrest the cells. For both experiments, samples were collected at the different timepoints as indicated in the figures. Cell cycle analysis was performed using the propidium iodide (PI) cell cycle assay. Briefly, cells were trypsinized, collected in a 1.5 ml Eppendorf tube, and washed. Cells were fixed with 200 μl of cold ethanol overnight at 4°C. Finally, myoblasts were incubated with 20 μg/ml PI staining solution at 37°C for 40 min, and data was collected using a Cellometer Spectrum instrument and analyzed with FCS Express 7 software as previously described (79, 80).

### RNA Sequencing (RNA-seq) and data analysis

RNA-seq was performed as described previously (17, 81). Briefly, proliferating (48 h) and differentiating (24 h) control and KO myoblasts (n = 2 biological replicates per group) were flash frozen in liquid nitrogen. RNA was extracted from frozen cell pellets using TRIzol, following the manufacturer’s protocol, and purified via chloroform extraction and isopropanol precipitation. The purified RNA was flash-frozen and stored for later use. Ribosomal RNA (rRNA) was depleted from 2 µg of total RNA using antisense tiling oligonucleotides and thermostable RNase H digestion (MCLabs; (82)). Samples were then treated with Turbo DNase (ThermoFisher) and purified using the Zymo RNA Clean & Concentrator kit. Strand-specific RNA-seq libraries were constructed from the rRNA-depleted RNA using the NEBNext Ultra II Directional Library Prep kit. RNA was fragmented at 94°C for 15 min prior to cDNA synthesis and library preparation. Libraries were amplified through 8 cycles of high-fidelity PCR, pooled, and sequenced on an Illumina NextSeq 2000 platform, achieving a depth of approximately 20 million uniquely mapped reads per sample.

Raw paired-end reads were processed using nf-core/rnaseq v3.22.2 (83) and Nextflow v25.10.2 (84). Reads were trimmed with Trim Galore/Cutadapt, aligned to the mouse GRCm39 genome (GENCODE vM34) (85) using STAR (86), and quantified with Salmon (87). Transcript counts were summarized at the gene level using tximeta/tximport (88). All libraries exhibited reverse-stranded orientation. DESeq2-normalized counts were used for visualization.

Differential expression was analyzed separately for each comparison using DESeq2 v1.50.2 (89), incorporating Salmon-derived transcript-length offsets. Statistical significance was determined using the Wald test, followed by Benjamini-Hochberg correction (90), with independent filtering enabled (91). Log_2_ fold changes were estimated using ashr shrinkage (92). Differentially expressed genes were defined by an adjusted *P* value < 0.05 and an absolute shrunken log_2_ fold change ≥ 1. No additional expression threshold was imposed.

Principal component analysis (PCA) was performed independently for proliferating and differentiating samples using DESeq2 variance-stabilized counts from the 500 most variable genes. Preranked gene set enrichment analysis (GSEA) (93) was performed using DESeq2 Wald statistics and 1,000 permutations in decoupler (94). Gene sets were obtained from mouse MSigDB (95), including Hallmark (96), Gene Ontology Biological Process (97), and Reactome (98), retaining sets containing 15-500 genes. Significance was defined as FDR < 0.05 after correction within each collection and comparison. Enrichment plots included the most significant positively and negatively enriched pathways and a predefined set of 13 myogenesis-related pathways.

Transcription factor activities were inferred using mouse DoRothEA regulons (confidence levels A-C) (99, 100) and decoupleR (94). Signaling pathway activities were estimated using PROGENy (101, 102). Both analyses used DESeq2 Wald statistics, with Benjamini-Hochberg correction applied independently to each comparison. These analyses reflect inferred regulatory activities based on target gene expression rather than direct measurements of protein or pathway activation.

### Cleavage under targets and release using nuclease (CUT&RUN)

CUT&RUN was performed as previously described (17, 81, 103–106), utilizing recombinant Protein A-MNase (pA-MNase; n = 2 biological replicates per group (107)). Nuclear extraction was carried out on 100,000 cells using a hypotonic buffer consisting of 20 mM HEPES-KOH (pH 7.9), 10 mM KCl, 0.5 mM spermidine, 0.1% Triton X-100, 20% glycerol, and freshly added protease inhibitors. The extracted nuclei were captured on concanavalin A-coated magnetic beads (40 µL per 100,000 nuclei; Polysciences). These bound nuclei were treated with a blocking buffer (20 mM HEPES, pH 7.5, 150 mM NaCl, 0.5 mM spermidine, 0.1% BSA, 2 mM EDTA, and fresh protease inhibitors), followed by multiple washes using a similar buffer lacking EDTA. Nuclei were then incubated with wash buffer containing the primary antibody (anti-CSRP2: Abclonal 7549 Lot number 0035000101; rabbit polyclonal IgG: Abcam ab37415, lot #GR3208186-1) for 1 h, followed by a 30 min incubation with pA-MNase in wash buffer. All incubations with the antibody and pA-MNase were performed at room temperature with gentle rotation. Samples were then cooled to 0°C in an ice-water bath, and pA-MNase was activated by the addition of 3 mM CaCl_2_. After a 22 min digestion, the reaction was quenched with 20 mM EDTA and 4 mM EGTA.

Genomic fragments were released by RNase A treatment and centrifugation. The resulting DNA fragments were processed for library preparation, which included end repair, adenylation, ligation of NEBNext stem-loop adapters, and purification using AMPure XP beads (Agencourt). Barcoded libraries were amplified by 15 cycles of high-fidelity PCR, purified again with AMPure XP beads, pooled, and sequenced on an Illumina NextSeq 2000 platform to a depth of approximately 10 million uniquely mapped reads. Paired-end FASTQ files were trimmed to 25 bp and mapped to the mm10 genome using Bowtie2 (options: -q -N 1 -X 1000; (108, 109)). Duplicate reads were removed using Picard (110) and reads with mapping quality (MAPQ) scores below 10 were filtered out using SAMtools (111). Fragments corresponding to factor-bound footprints (1–120 bp) were extracted using SAMtools (111) and a custom awk script. The processed reads were normalized to RPKM using deepTools (options: -bs 1 --normalizeUsing RPKM; (112)) and converted into bigWig files.

CUT&RUN peaks were identified using HOMER (113), with IgG-targeted CUT&RUN samples serving as controls. Motifs were identified from these peaks using default parameters in HOMER. Heatmaps were generated using deepTools (computeMatrix with options -a 2000 -b 2000 -bs 20 --missingDataAsZero) and visualized with plotHeatmap. Gene Ontology (GO) analysis was performed on peaks consistently present across both CUT&RUN replicates using Metascape (114). To account for myoblast-specific background, only genes with a DESeq2 baseMean ≥ 1 in CUT&RUN data were included. The background gene list comprised all genes with a baseMean ≥ 1 in control cells. *P*-values were adjusted for multiple testing using the Benjamini-Hochberg correction (FDR = 0.05).

### Integration of CUT&RUN and RNA-seq datasets

CUT&RUN and RNA-seq datasets were integrated based on gene lists identified as significantly upregulated or downregulated using DESeq2 results (adjusted p-value < 0.05) and CUT&RUN peak files, as described above. A BED file containing differentially expressed gene (DEG) promoters was generated using the UCSC Table Browser (115), where promoters were defined as regions spanning 1 kb upstream of UCSC RefGene transcription start sites. Direct overlaps between CUT&RUN peaks and DEG promoters were identified using the HOMER mergePeaks function (options:-d given) (113). Overlapping regions were annotated using the HOMER annotatePeaks.pl function, and the resulting file was manually separated into specific overlap groups (113). BED files for each combination of CUT&RUN peaks and DEG promoter regions were generated and used as input for subsequent Gene Ontology (GO), Genome Ontology, and motif enrichment analyses via the HOMER annotatePeaks.pl and findMotifs.pl functions (113). A background gene list consisting of all genes expressed in these experiments (DESeq2 baseMean ≥ 1) was used to control potential overrepresentation of motif sequences.

### Murine model of cardiotoxin injection for muscle injury

Animal studies were conducted in accordance with the Guide for the Care and Use of Laboratory Animals and were approved by the Institutional Animal Care and Use Committee (IACUC) at Wesleyan University (Protocol No. 2023_0606 Padilla-Benavides). All procedures were performed in compliance with institutional and federal guidelines to minimize animal pain and distress.

Muscle injury experiments were performed as described by Li *et al*. (116). Briefly, prior to the procedure, the isoflurane anesthetic station was checked to ensure proper functionality. The station operates via oxygen flow from a tank, which passes through an oxygen flowmeter attached to the isoflurane vaporizer. The vaporizer controls the percentage of isoflurane delivered to the anesthetic chamber or nose cone. For induction, the vaporizer was set to 4-5% (v/v) isoflurane, which was reduced to 2% (v/v) for maintenance during the procedure. Mice were weighed, and their wellness was assessed. The oxygen tank was set to a flow rate of 2 L/min, and the mice were placed in the anesthetic chamber. To prevent isoflurane from escaping into the environment, the connection to the nose cone was closed during this step. Once anesthetized, mice were transferred to the nose cone, and isoflurane delivery was adjusted to 2% (v/v). With the mouse positioned face-down, 0.5-1 mL of sterile 0.9% saline was administered subcutaneously using a 24-gauge needle. For surgical preparation, the mouse was turned onto its back. Hair was removed from the hind legs using a small electric razor, to ensure visibility of the TA muscle tendon. The area was thoroughly cleaned after cream application to minimize skin irritation. Proper anesthetic depth was confirmed by the absence of a foot withdrawal reflex to gentle pinching.

To induce injury, the tibialis anterior (TA) muscle was injected with 50 µL of cardiotoxin (CTX) saline solution using an insulin syringe. The needle was inserted parallel to the tibia bone at the junction of the TA tendon and muscle, and the CTX was delivered as the needle traveled toward the knee. Hypercontraction of the TA muscle, indicated by foot retraction, confirmed successful injection. Post-surgery, mice were transferred to a recovery chamber maintained at 37°C until ambulatory. They were then moved to a sterile recovery cage. Mice were allowed to recover for 7 days and then sacrificed. Tissues were dissected and collected for further analyses.

### Hematoxylin and Eosin (H&E) staining of TA muscle cross-sections

Hematoxylin and eosin (H&E) staining was performed on TA muscle cross-sections at room temperature. Slides were rehydrated by immersing them in deionized water (ddH_2_O) for 2 min. Following rehydration, the slides were incubated with Mayer’s hematoxylin for 10 min, with intermittent shaking to ensure even staining. After hematoxylin staining, the slides were rinsed in water for 10 s and immersed in a saturated Li_2_CO_3_ solution for 1 min to enhance nuclear bluing. Slides were then washed twice in water for 10 s each and subsequently immersed in 70% ethanol for 1 min. Counterstaining was performed by incubating the slides in Eosin Y solution for 5 min. Afterward, the slides were sequentially rinsed for 1 min each in 70% ethanol, 100% ethanol (primary and secondary rinses), and xylene (primary and secondary rinses). Stained sections were imaged using a light microscope, and the diameters of individual myofibers were measured using MouseLand/Cellpose software (117).

### Immunofluorescent staining of muscle cross-sections

Slides were prepared following a standard method (118). Briefly, slides were brought to room temperature, washed with PBS, and fixed with 4% paraformaldehyde (PFA, w/v) for 10 min. Fixed slides were washed twice with PBS for 5 min each before undergoing heat-induced epitope retrieval. Antigen retrieval was performed by incubating the slides in a solution of 0.1 M citric acid, 0.1 M sodium citrate, and 0.2% Tween 20 at 98°C for 10 min. Afterward, slides were washed twice with TBS for 5 min each and permeabilized with a solution containing 0.1 M glycine and 0.1% Triton X-100 in TBS. Permeabilization was conducted on a shaker for 10 min, followed by two additional washes with TBS for 5 min each. Blocking was performed by applying a solution containing 5% goat serum (v/v) and 2% BSA (w/v) in TBST to the slides and incubating them at room temperature for 1 h. After blocking, the slides were incubated overnight at 4°C with the primary antibody solution. Then, slides were washed three times with TBST and incubated with the secondary antibody solution for 1 h at room temperature. Stained sections were imaged using a Leica SP8 confocal microscope.

### Statistical analyses

In all experiments, data are presented as the mean ± standard error (SE) from three independent biological replicates. Statistical analyses were conducted using GraphPad Prism 7.0b (Dotmatrics, Boston, MA). For comparisons involving multiple data points, one-way analysis of variance (ANOVA) was performed, followed by Bonferroni’s post hoc test to assess statistical significance. Results with a *P*-value of <0.05 were considered statistically significant.

## RESULTS

### Identification of mCSRP2 as a Cu binding protein and phylogenetic analyses

We previously demonstrated that Cu is essential for primary myoblast proliferation and differentiation, with Cu depletion inhibiting these processes (15, 17, 50). Using our established primary myoblast model where CuSO_4_ supplementation improves cell proliferation, we were able to identify Cu binding proteins using an X-ray fluorescence coupled to mass spectrometry approach previously reported (XRF/MS; **Fig. 1A**; (15, 17, 44)). Briefly, non-denatured protein samples of whole cell extracts from proliferating myoblasts treated with or without Cu were separated in native PAGE and subjected to XRF, which revealed a distinct Cu signal in Cu-treated samples. MS analyses identified CSRP2 as a potential candidate for Cu binding due to the presence of Cys and His motifs, as we have previously done for other proteins (15, 17). Additional Cu binding proteins detected in this sample were cytochrome *c* oxidase and the mitochondrial Cu-transporter Slc25a3 (**Fig. 1A**), which are known to also influence muscle cell development and function (15, 119).

**Figure 1.**
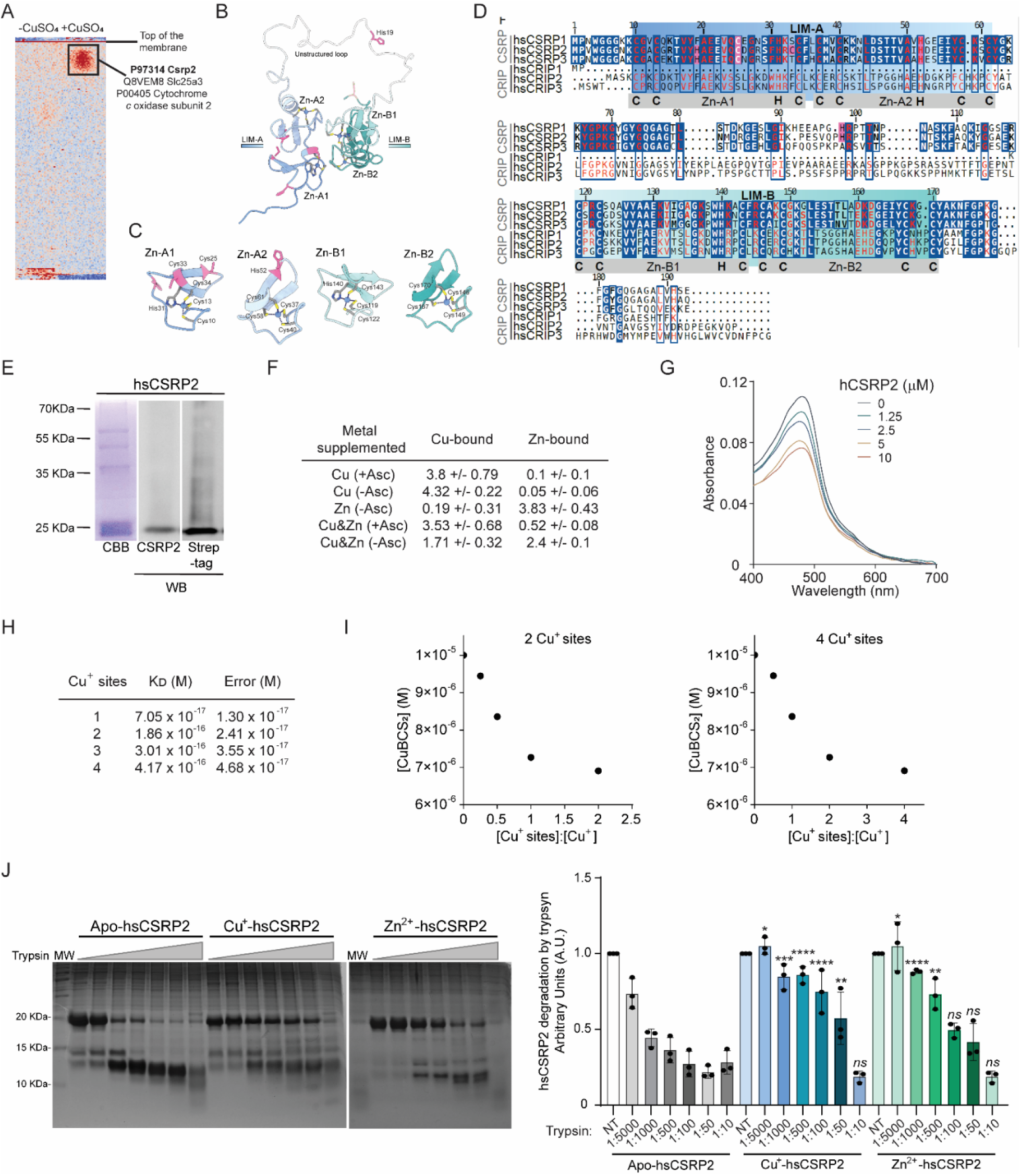
Identification, phylogenetic analyses and characterization of CSRP2 as a Cu^+^-binding protein. **A.** Synchrotron-based X-ray fluorescence analysis, combined with protein sequencing by mass spectrometry of native PAGE gels from whole-cell extracts of proliferating primary myoblasts (24 h post-stimulation), identified mCSRP2 in a region enriched with Cu (red box). Additional cuproproteins identified in this fraction were the mitochondrial Cu^+^-transporter Slc25A3 and cytochrome *c* oxidase **B.** AlphaFold-predicted structural model of human CSRP2 (hsCRSP2). The two LIM domains are colored either dark blue for the N-terminal LIM (LIM-A) or light blue for the C-terminal LIM (LIM-B). **C.** Residues predicted to coordinate Zn ions based on similarity to other LIM-containing proteins are shown as ball-and-stick models, and each putative Zn-binding site is labeled. The location of additional His and Cys residues found outside those Zn-binding residues are colored red and yellow, respectively and highlighted with similarly colored arrows. **D.** Alignment of Zn-binding motifs between CSRP and CRIP homologs in human. For LIM-A, canonical Zn-binding residues are shaded grey. Additional His or Cys residues in the LIM-A domains of CSRP paralogs are shaded red or yellow, respectively. **E.** Representative Coomassie Brilliant Blue (CBB) gel and western blots of recombinant hsCSRP2 purified from *E. coli*, detected using an anti-CSRP2 and anti-Strep-tag antibodies. **F.** Cu and Zn binding stoichiometry of hsCSRP2 metalated under reducing (+Asc) and non-reducing conditions (-Asc) determined by AAS. The data represents the average of three independent experimental replicates +/-SE. **G.** Determination of the hsCSRP2 Cu^+^ dissociation constant (*K*) using the BCS competition assay. Representative spectrophotometric titration of 10 μM Cu^+^, 30 μM BCS, with increasing concentrations of hsCSRP2 (1.25 - 10 μM). The drop in absorbance at 483 nm with each protein addition was used to calculate the Cu⁺ binding *K* by fitting of the data to the equilibrium equation for the competition reaction. **H.** Calculations were based on models assuming between one and four Cu⁺ binding sites per hsCSRP2 molecule. **I.** Representative fitting curves for *K* determination using models with either two or four Cu⁺ binding sites. **J.** Representative CBB gel and quantification of apo-hsCSRP (left panel) or metallated with either Cu^+^ (middle panel) or Zn^2+^ (right panel) subjected to limited proteolysis with increasing concentrations of trypsin. Densitometric quantification of purified recombinant hsCSRP2 degradation bands shown in limited proteolysis CBB gels. N=3, *P < 0.05; **P < 0.01; ***P < 0.001; ****P < 0.0001.

CSRP2 is a 21 kDa LIM domain protein comprising 193 amino acids, encoded by the *CSRP2* gene and known to bind Zn (45). As with other LIM-containing proteins, the CSRP1, CSRP2, and CSRP3 LIM domains are predicted to bind two Zn ions with the conserved C-X2-C-X17-H-X2-C-X2-C-X2-C-X17C-X2-C motif, for a total of 4 putative Zn binding sites per protein **(Fig. 1B,C).** Compared to the closely related CRIP family (17), the N-terminal LIM domain, referred to here as LIM-A, has additional histidine and/or cysteine residues (**Fig. 1D**), with hsCSRP2 containing additional histidine and cysteine residues that could feasibly impact the N-terminal-most metal binding site (**Fig. 1C).** The C-terminal LIM domain of the CSRP paralogs, referred to as LIM-B, does not have additional potential metal binding residues outside of the Zn finger residues, unlike HsCRIP2 and HsCRIP3, which have an extra HxxH motif (**Fig. 1D**). As with CRIP2 and CRIP3, the CSRP LIM domains are separated by a largely unstructured loop (**Fig. 1B**; (17)), with a histidine residue unique to CSRP1 and CSRP2 (**Fig. 1B,D**).

The CSRP-like family is found throughout the Opisthokonta lineage, including fungi and other major clades **(Supp. Fig. 1).** The closest non-opisthokonta homologs are in Amoebozoa and in the SAR group, while the closest LIM families (based on the sequence similarity network) are the CRIPs and the PLIM/WLIM proteins found in land plants along with the LIMA1 family from Opisthokonta and Amoebozoa **(Supp. Fig. 1).** The CRIP family likely evolved by duplication of an ancient metazoan CSRP ancestor and is only identified in Eumetazoa **(Supp. Fig. 1)**. Most CSRP-like proteins contain either one or two LIM domains, with arthropods commonly having three or more LIM domains **(Supp. Fig. 1)**. Uniquely, rotifers have distinct CSRP-like proteins that form separate similarity clusters (labeled Rotifera-1 or -2; **Supp. Fig. 2).** Rotifera-1 members tend to be single LIM domain proteins, while Rotifera-2 members tend to have double LIM domains **(Supp. Fig. 2)**. Human and mice have three CSRP proteins (CSRP1, CSRP2, and CSRP3) each with two LIM domains. Like the CRIP proteins, the CSRP proteins do not have annotated functional domains outside the LIM domains, as are often found in other groups of LIM domain proteins. Based on phylogenetic reconstruction, the duplications resulting in three human and three mouse CSRP proteins likely occurred in the last common ancestor of Craniata given the presence of distinct CSRP1, CSRP2, and CSRP3 ortholog groups in craniates but not in other chordates **(Supp. Fig. 1).**

### CSRP2 is a high affinity Cu binding protein

Considering the conserved metal binding signature of mCSRP2, we postulated that Cu^+^ could bind at or near the Zn-binding site of hsCSRP2. The predicted structure of hsCSRP2 combined with metal-binding site prediction (MIB2 (65, 66, 120)) reveals potential Cu-binding residues, predominantly within the zinc-fingers **(Fig. 1B,C, D**). To test the Cu^+^-binding properties of hsCSRP2, the recombinant protein was expressed and purified from *E. coli* (**Fig. 1E),** and we determined its metal-binding stoichiometry, affinity for Cu^+^, redox potential and stability in the presence of the metal. Chelated hsCSRP2 was incubated with a 10-fold molar excess of CuSO_4_ in the presence or absence of ascorbate, which acts as a reducing agent to maintain the ion in its reduced Cu^+^ state. Independent samples were incubated with either 10-fold molar excess of ZnSO_4_ or with a 5-fold molar excess of CuSO_4_ and a 5-fold molar excess ZnSO_4_. After unbound metal was removed, the protein was mineralized, and binding stoichiometry was quantified using AAS. Our results indicate that hsCSRP2 binds up to four Cu^+^, Cu^2+^ or Zn^2+^ atoms per protein molecule (**Fig. 1F**). When incubated with Cu and Zn, hsCSRP2 predominately bound Cu, at a ratio of 3.5:0.5 of Cu:Zn unless the reducing agent was excluded, in which case, more Zn was bound, at a ratio of 1.7:2.4 Cu:Zn (**Fig. 1F**).

To evaluate the strength of Cu^+^ binding by CSRP2, we performed Cu^+^ competition experiments using the chromogenic high affinity Cu⁺ binding ligand bathocuproine disulfonate (BCS). Purified hsCSRP2 effectively competed with BCS for Cu⁺ binding, as indicated by a significant decrease in absorbance at 483 nm. This reduction reflects a decrease in the concentration of the [Cu(BCS)_2_]^3-^ complex, as Cu⁺ binds to hsCSRP2 (**Fig. 1G**). Fitting the experimental data to the equilibrium equation for the competition reaction shows that hsCSRP2 binds Cu⁺ with a dissociation constant (*K_D_*) of 4.17 ± 0.47 x 10^-16^ M when considering four Cu^+^ ions per protomer. **Figure 1H** and **1I** show the discrimination of Cu⁺ binding affinities if other thermodynamically indistinguishable Cu^+^:hsCSRP2 ratios occur in the metal competition assay. The sub femtomolar Cu⁺ binding affinity of hsCSRP2 is comparable with the affinity of other high affinity Cu^+^ binding proteins (17, 76–78, 121–123).

To investigate whether differential metal binding induces conformational changes that alter ligand-induced stability of proteins, we assessed the stability of hsCSRP2 using limited proteolysis experiments. hsCSRP2 was subjected to trypsin digestion in the presence and absence of Cu or Zn to assess how metal binding affects its susceptibility to enzymatic cleavage (**Fig. 1J**). The results showed that the protein was significantly protected from trypsin digestion in the presence of both metals, suggesting that metal binding induces conformational changes that reduce the protease-accessibility. Notably, the protection was more pronounced with Cu, indicating a stronger or more stabilizing interaction compared to Zn (**Fig. 1J**). These findings imply that Cu binding induces a specific structural rearrangement that enhances the resistance of hsCSRP2 to proteolysis, potentially reflecting differences in metal coordination geometry or binding site specificity. This differential stabilization could be relevant to the functional dynamics of hsCSRP2 in metal-rich environments or its regulation by Cu and Zn in a biological context.

### CSRP2 is predominantly expressed in proliferating myoblasts

To evaluate the effects of Cu availability on mCSRP2 protein abundance and subcellular distribution, murine primary myoblasts were cultured under proliferating and differentiating conditions in the presence or absence of Cu supplementation, insulin, or the Cu chelator TEPA **(Fig. 2)**. Western blot and densitometric analyses revealed that mCSRP2 protein levels were significantly higher in proliferating myoblasts and decreased upon transition to differentiation conditions, irrespective of treatment (**Fig. 2A,B**). Although Cu supplementation resulted in a trend toward increased mCSRP2 protein abundance during proliferation, neither Cu supplementation nor TEPA treatment significantly altered total mCSRP2 protein levels relative to basal conditions.

**Figure 2.**
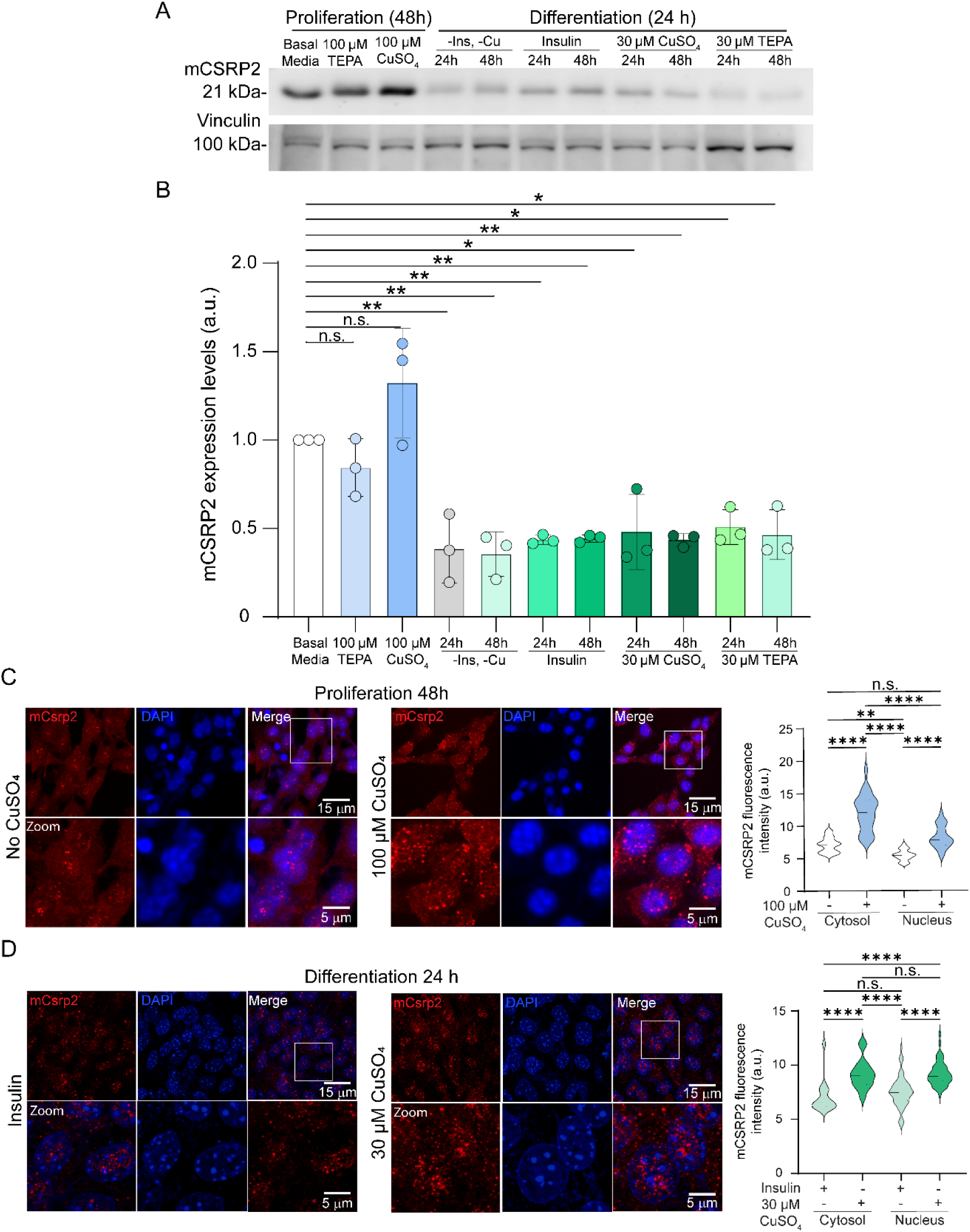
Effect of Cu supplementation in mCSRP2 expression and localization in proliferating and differentiating primary myoblasts. **A**. Representative western blots of mCSRP2 protein levels in proliferating (48 h) and differentiating (24 h) myoblasts in the presence or absence of insulin, CuSO_4_, and the Cu-chelator TEPA. Anti-vinculin antibody was used as a loading control. **B**. Densitometric quantification of mCSRP2 bands in proliferating and differentiating primary myoblasts shown in A. N=3, *P < 0.05; **P < 0.01. **C.** Representative confocal microscopy images and quantification of the cytosolic and nuclear localization of mCSRP2 (red) in proliferating myoblasts cultured in basal media (left) and Cu-supplemented (right). **D.** Representative confocal microscopy images and quantification of the cytosolic and nuclear localization of mCSRP2 in differentiating myoblasts induced in the presence of insulin or CuSO_4_. Nuclei were counterstained with DAPI (blue); N=3, **P < 0.01; ****P < 0.0001

Confocal microscopy revealed that mCSRP2 localized to both the cytosol and nucleus of proliferating (**Fig. 2C**) and differentiating (**Fig. 2D**) myoblasts, exhibiting a punctate staining pattern. Quantitative analysis of fluorescence intensity demonstrated that Cu supplementation significantly increased mCSRP2-associated fluorescence in both subcellular compartments under proliferating and differentiating conditions. Notably, proliferating myoblasts exhibited a more pronounced Cu-associated increase in cytosolic fluorescence. We also attempted to assess mCSRP2 subcellular distribution following TEPA treatment; however, Cu chelation resulted in substantial cell death and reduced cell numbers (50), precluding reliable immunofluorescence analysis. Collectively, these findings indicate that mCSRP2 protein abundance is associated with the myogenic state, whereas Cu availability influences its compartment-specific fluorescence intensity. The higher abundance of mCSRP2 in proliferating myoblasts suggests a potential role in the regulation of myoblast proliferation.

### CSRP2 is required for proper myoblast proliferation

To investigate the physiological role of mCSRP2 in skeletal muscle, we utilized the CRISPR/Cas9 system to generate *mCSRP2*-depleted primary myoblasts. Two lentiviral constructs were designed encoding distinct sgRNAs targeting intron-exon junctions of the *mCSRP2* gene (**Fig. 3A**), enabling the generation of stable *mCSRP2*-knockout (KO) cells. Myoblasts transduced with an empty vector (EV) served as negative controls. Following lentiviral transduction and puromycin selection, depletion of mCSRP2 protein was confirmed by western blot and densitometric analyses (**Fig. 3B**).

**Figure 3.**
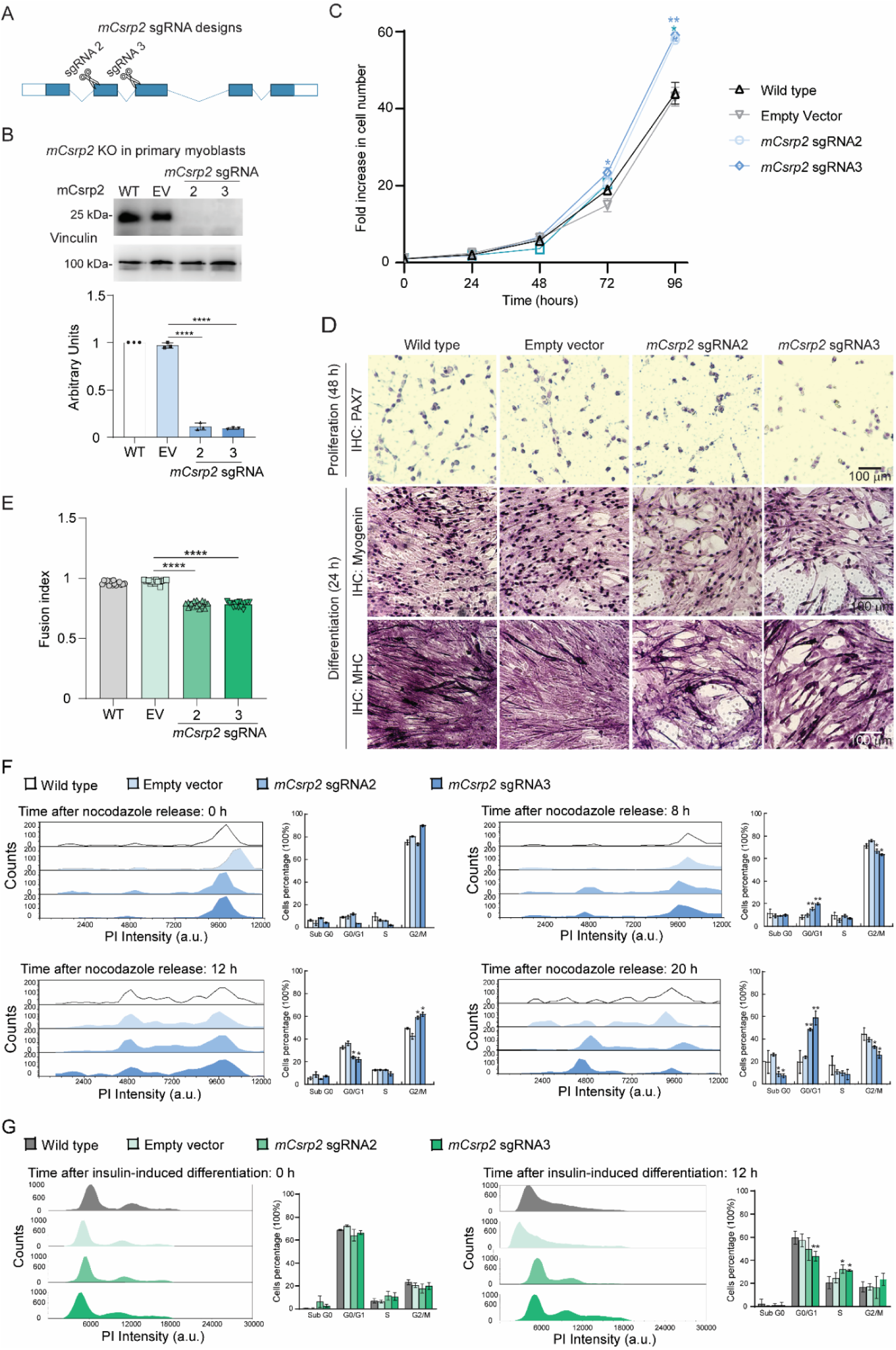
CRISPR/Cas9-mediated deletion of *mCsrp2* affects myoblast proliferation, differentiation, and cell cycle progression. **A.** Schematic representation of two sgRNAs designed to delete *mCsrp2* using the CRISPR/Cas9 system in primary myoblasts. The constructs were targeted to intron-exon boundaries. **B**. Representative western blot (top) and densitometric quantification (bottom) of mCSRP2 protein levels in proliferating (48 h) and differentiating (24 h) primary myoblasts. Wild type (WT), empty vector (EV) and two strains transduced with either sgRNA (namely 2 or 3) are shown. Vinculin was used as a loading control. *N* = 3; ****P < 0.0001. **C.** Cell counting assay over 96 h comparing wild type (WT), empty vector (EV) control, and *mCsrp2*-depleted (sgRNA2 and sgRNA3) primary myoblasts. Data represent the mean ± SE of three biologically independent experiments. Statistical analyses compared EV *vs*. KO myoblasts. *P < 0.05; **P < 0.01; ***P < 0.001; ****P < 0.0001. **D.** Representative light micrographs of proliferating myoblasts immunostained for PAX7 (top panel) at 48 h, and differentiating myoblasts immunostained for myogenin (middle panel) and myosin heavy chain (MHC, lower panel) after 24 h of inducing differentiation (*N* = 3). **E.** Calculated fusion index for controls and two different *mCsrp2* sgRNA-transduced myoblast clones. Data represents the mean ± SE of three independent biological experiments. **P < 0.01; ***P < 0.001; ****P < 0.0001. **F.** Cell cycle analysis of nocodazole-synchronized proliferating primary myoblasts lacking *mCsrp2*. Quantification was performed at different time points after release (0 h, 8 h, 12 h and 20 h). *N* = 3; *P < 0.05; **P < 0.01. **G.** Cell cycle analysis of insulin-stimulated differentiation in *mCsrp2*-deficient primary myoblasts. Quantification was performed at 0 h and 12 h after differentiation stimulus. *N* = 3; *P < 0.05; **P < 0.01.

The impact of *mCSRP2* deletion on myoblast proliferation was assessed through a 96 h cell counting assay, revealing a significant increase in proliferation rates in the KO cells (**Fig. 3C**). Immunohistochemical analysis of the myogenic progenitor marker Pax7 demonstrated no changes in the expression of this transcription factor upon *mCSRP2* deletion, suggesting that its loss does not affect this key marker of proliferation (**Fig. 3D, top panel**). Then, the role of mCSRP2 in differentiation was further evaluated by analyzing the expression of differentiation markers myogenin (**Fig. 3D, middle panel**) and myosin heavy chain (**Fig. 3D, bottom panel**). To this end, differentiation was induced in cultures supplemented with insulin for 24 h and immunohistochemical analysis revealed improper differentiation in *mCSRP2*-deficient myoblasts. Both markers revealed abnormal spacing between myotubes. Fusion index, a measure of myoblast fusion efficiency, showed an approximately 20% reduction in fusion efficiency in mCSRP2-depleted myoblasts relative to controls (**Fig. 3E**). Collectively, these results highlight the dual role of mCSRP2 in modulating myoblast proliferation rates and, consequently, ensuring proper differentiation in cultured skeletal muscle cells.

### *mCSRP2* deletion accelerates cell cycle in proliferating myoblasts and may impair proper cell cycle exit during differentiation

Myoblasts lacking *mCsrp2* presented an increased proliferation rate (**Fig. 3C**), suggesting that CSRP2 may regulate the cell cycle and consequently influence myoblast growth. To investigate this, we performed a nocodazole-synchronized cell cycle analysis in proliferating myoblasts derived from control cells and the *mCsrp2*-depleted clones. Using standard propidium iodide (PI) staining, the DNA content was assessed to monitor cell cycle progression. Cells were synchronized in G2/M phase with nocodazole for 16 h and then released into normal media, with measurements collected at 0, 8, 12, and 20 h post-release. Analysis of cell cycle distribution following release from nocodazole-induced arrest revealed altered cell cycle dynamics in *mCsrp2*-depleted myoblasts (**Fig. 3F**). All experimental groups exhibited predominant accumulation in G2/M at 0 h. However, 8 h post-release, the *mCsrp2*-depleted myoblasts exhibited an increased proportion of cells in G0/G1 and a concomitant reduction in the G2/M population, suggesting earlier progression out of G2/M. At 12 h post-release, a greater proportion of *mCsrp2*-depleted cells was detected in G2/M relative to controls and by 20 h, both *mCsrp2*-depleted clones exhibited a marked enrichment in G0/G1 and a reduction in the G2/M population. Collectively, these findings suggest that *mCsrp2* depletion alters the temporal progression of the cell cycle, consistent with the increased proliferation rates observed in these cells (**Fig. 3C**).

To further explore the implications of cell cycle dysregulation, we tested whether differentiating cells could arrest upon induction of myogenesis, as myoblasts must arrest and exit the cell cycle to initiate the differentiation process. Differentiation was induced with insulin, but no nocodazole was included in the culture media. DNA content was measured at 0 and 12 h after the differentiation stimuli. While control cells showed cell cycle arrest indicative of successful differentiation initiation, *mCsrp2*-depleted myoblasts continued to exhibit cell cycle activity at 12 h (**Fig. 3G**). We were unable to determine later timepoints, as fusion of control cells rendered unreliable data after the 12 h timepoint. The failure to properly exit the cell cycle of KO cells suggested a disruption in the normal transition from proliferation to differentiation, potentially causing the impaired differentiation phenotype observed in these cells. In summary, loss of *mCsrp2* leads to accelerated cell cycle progression and disrupts the ability of myoblasts to exit the cell cycle during differentiation. The data points to a role for mCSRP2 in coordinating cell cycle control and differentiation in myoblasts.

### Primary myoblasts lacking *mCsrp2* exhibit elevated Cu levels in proliferation and differentiation stages

Myoblasts require substantial levels of Cu during differentiation to support essential processes (15, 17, 18, 50), but the redox potential of Cu makes it toxic if not tightly regulated (1, 2). Considering the high affinity of hCSRP2 for Cu observed *in vitro* (**Fig. 1**), we hypothesized that its deletion may disrupt Cu homeostasis, leading to an imbalance that negatively impacts myoblast function and proper muscle development. To test this hypothesis, we analyzed Cu levels in both proliferating and differentiating myoblasts under varying conditions. Proliferating myoblasts were cultured for 48 h in media with no added Cu or supplemented with Cu, while differentiating myoblasts were cultured for 24 h in media with no Cu, insulin, or Cu-supplemented media. Cells were washed with cold PBS, mineralized, and whole cell Cu levels were measured using AAS. In proliferating myoblasts lacking mCSRP2, Cu levels were elevated under both no Cu and Cu-supplemented conditions compared to controls **(Fig. 4A)**. Similarly, in differentiating myoblasts, the KO cells showed increased Cu levels both in the absence and in the presence of insulin **(Fig. 4B)**. Interestingly, when cultured in Cu-supplemented media, differentiating *mCSRP2*-deficient cells displayed Cu levels comparable to control cells, indicating that Cu supplementation may partially mitigate the dysregulation observed in these cells **(Fig. 4B)**.

**Figure 4.**
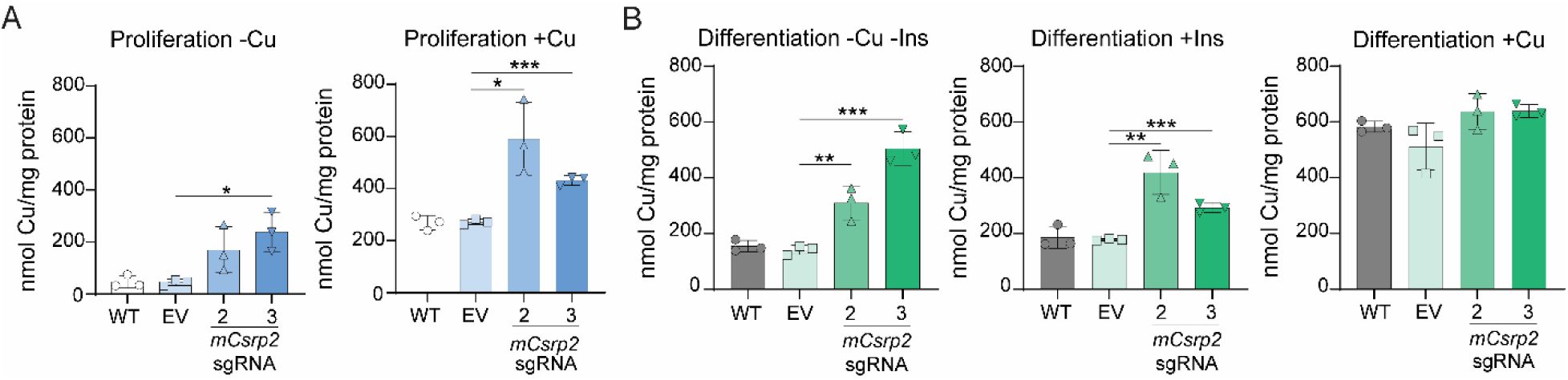
Myoblasts lacking mCSRP2 exhibit elevated intracellular Cu levels. **A.** Whole-cell Cu content of proliferating primary myoblasts cultured in basal medium without Cu supplementation (left panel) or supplemented with 100 µM CuSO_4_ (right panel). B. Whole-cell Cu content of primary myoblasts cultured under differentiation conditions in the absence of Cu supplementation and insulin (-Cu-Ins), in the presence of insulin (left panel), or supplemented with 30 µM CuSO_4_ (right panel). Cu content was determined by atomic absorption spectroscopy (AAS). Data represents the distribution of measurements obtained from three independent biological experiments. *P < 0.05; **P < 0.01; ***P < 0.001.

### mCSRP2 regulates transcriptional programs associated with myoblast proliferation

To investigate the transcriptional consequences of *mCsrp2* depletion, we performed RNA-seq analysis of primary myoblasts under proliferating (48 h) and differentiating (24 h; **Supp. Table 3**) conditions. Principal component analysis (PCA) separated WT and KO samples along PC1, which accounted for 93.5% of the variance (**Supp. Fig. 4A,B**). These data agree with the phenotype described above and suggests that *mCsrp2* depletion shifts the transcriptional profile of proliferating myoblasts. Approximately 80% and 15% of the differentially expressed genes (DEGs) detected in *mCsrp2* KO cells corresponded to mRNAs and small non-coding RNAs, respectively (**Supp. Fig. 4C**).

Analysis of selected myogenic and cell cycle regulatory genes revealed that *mCsrp2* depletion significantly reduced the expression of *Myh3, Myh8*, and *Acta1* in proliferating myoblasts, whereas the expression of key myogenic regulatory factors, including *Myod1, Myog*, and *Myf5*, remained largely unchanged (**Fig. 5A**). As expected, differentiation of EV control myoblasts induced the expression of myogenic markers and reduced the expression of proliferation-associated genes, including *Mki67* and *Ccnb1*. Global differential expression analysis of proliferating mCsrp2-depleted myoblasts identified 379 differentially expressed genes (DEGs), of which 137 were upregulated and 242 were downregulated (**Fig. 5B**). Collectively, these findings indicate that mCSRP2 depletion alters the transcriptional landscape of proliferating myoblasts, including the expression of genes associated with skeletal muscle development.

**Figure 5.**
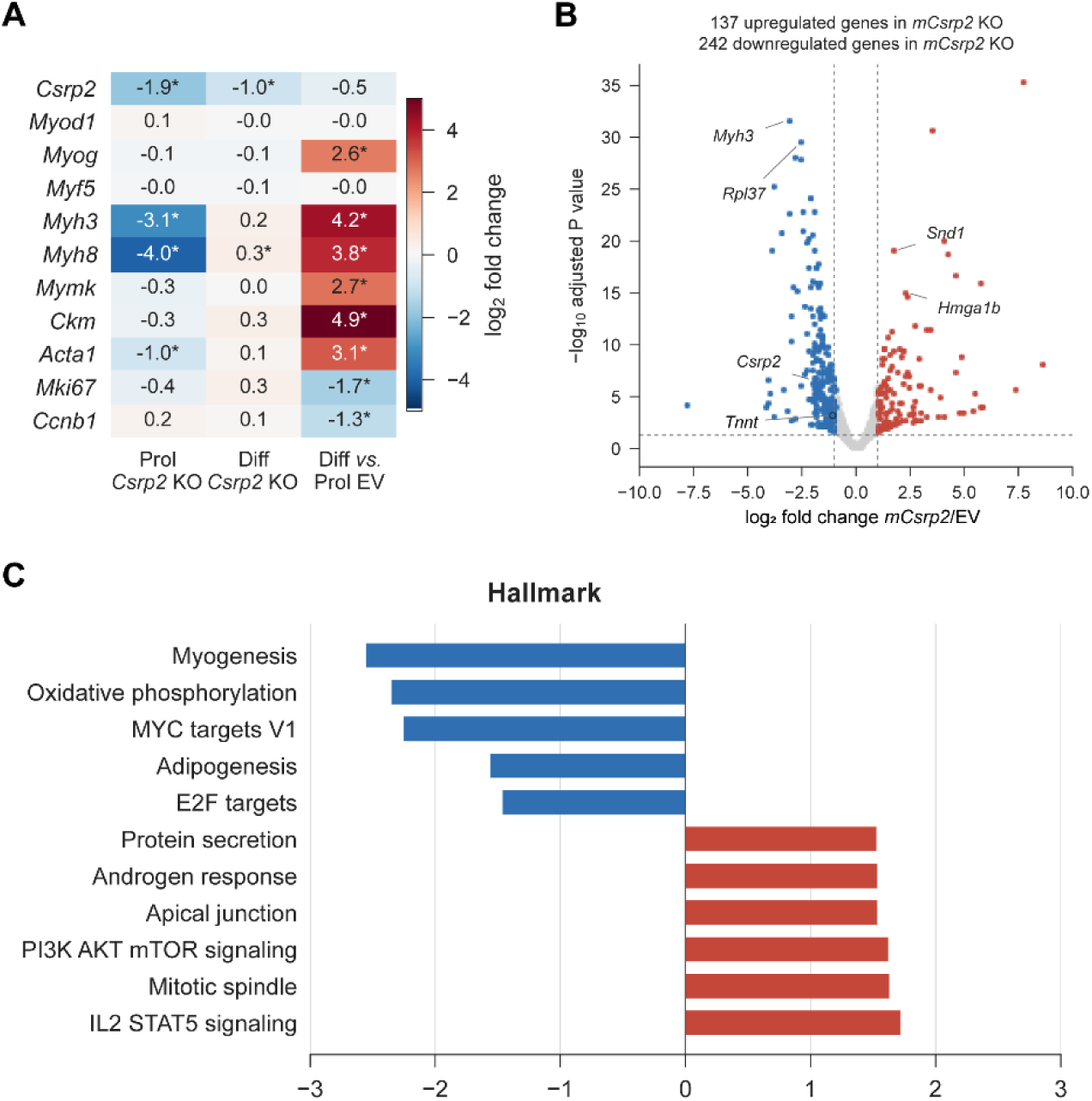
RNA-seq analysis reveals altered myogenic and metabolic transcriptional programs in proliferating *mCsrp2* knockout myoblasts. A. Heatmap showing log_2_ fold changes in selected myogenic and cell-cycle regulatory genes in proliferating and differentiating *mCsrp2* knockout (KO) myoblasts relative to empty vector (EV) controls. Proliferating *vs.* differentiating EV myoblasts are also depicted. Asterisks indicate significantly differentially expressed genes (adjusted P < 0.05 and |shrunken log_2_ fold change| ≥ 1). B. Volcano plot of differentially expressed genes in proliferating *mCsrp2* KO myoblasts, identifying 379 genes (137 upregulated and 242 downregulated). Selected genes are labeled. C. Gene set enrichment analysis (GSEA) of Hallmark pathways in proliferating *mCsrp2* KO myoblasts. Bars represent normalized enrichment scores (NES). RNA-seq was performed using two biological replicates per condition.

Gene set enrichment analysis (GSEA, **Supp. Table 4**) revealed reduced enrichment of myogenesis (NES =-2.55), oxidative phosphorylation (-2.35), MYC targets (-2.25), cytoplasmic translation (-2.92), and respiratory electron transport (-2.90). Conversely, PI3K-AKT-mTOR, IL-2STAT5, and mitotic spindle signatures were positively enriched (**Fig. 5C**). Transcription factor activity inference identified increased MAZ, KLF9, and GABPA activities and reduced ZFP263 and ZBTB7A activities (**Supp. Fig. 4D**). These factors have been implicated in cell cycle regulation, metabolic homeostasis, and differentiation. Although their specific contributions remain to be established, these changes may reflect alterations in transcriptional networks associated with myoblast proliferation upon mCSRP2 depletion. Together, these observations link mCSRP2 depletion to altered myogenic, metabolic, and cell cycle-related transcriptional programs in proliferating myoblasts.

### Cu availability redirects mCSRP2 chromatin occupancy in proliferating myoblasts

Given the nuclear localization of mCSRP2 in proliferating primary myoblasts, we hypothesized that it associates with chromatin and that this association could be influenced by Cu availability. We therefore performed CUT&RUN for mCSRP2 in proliferating myoblasts cultured under basal or Cu-supplemented conditions, followed by motif enrichment and Gene Ontology (GO) analyses **(Fig. 6; Supp. Tables 5, 6)**. These analyses revealed distinct regulatory signatures associated with Cu availability that occur at the transcription start sites (TSSs; **Supp. Fig. 5**). Peaks were classified into three groups: basal conditions (-Cu only), Cu-supplemented only (+Cu), and Cu-independent representing targets bound under both conditions (-Cu and +Cu; **Fig. 6**).

**Figure 6.**
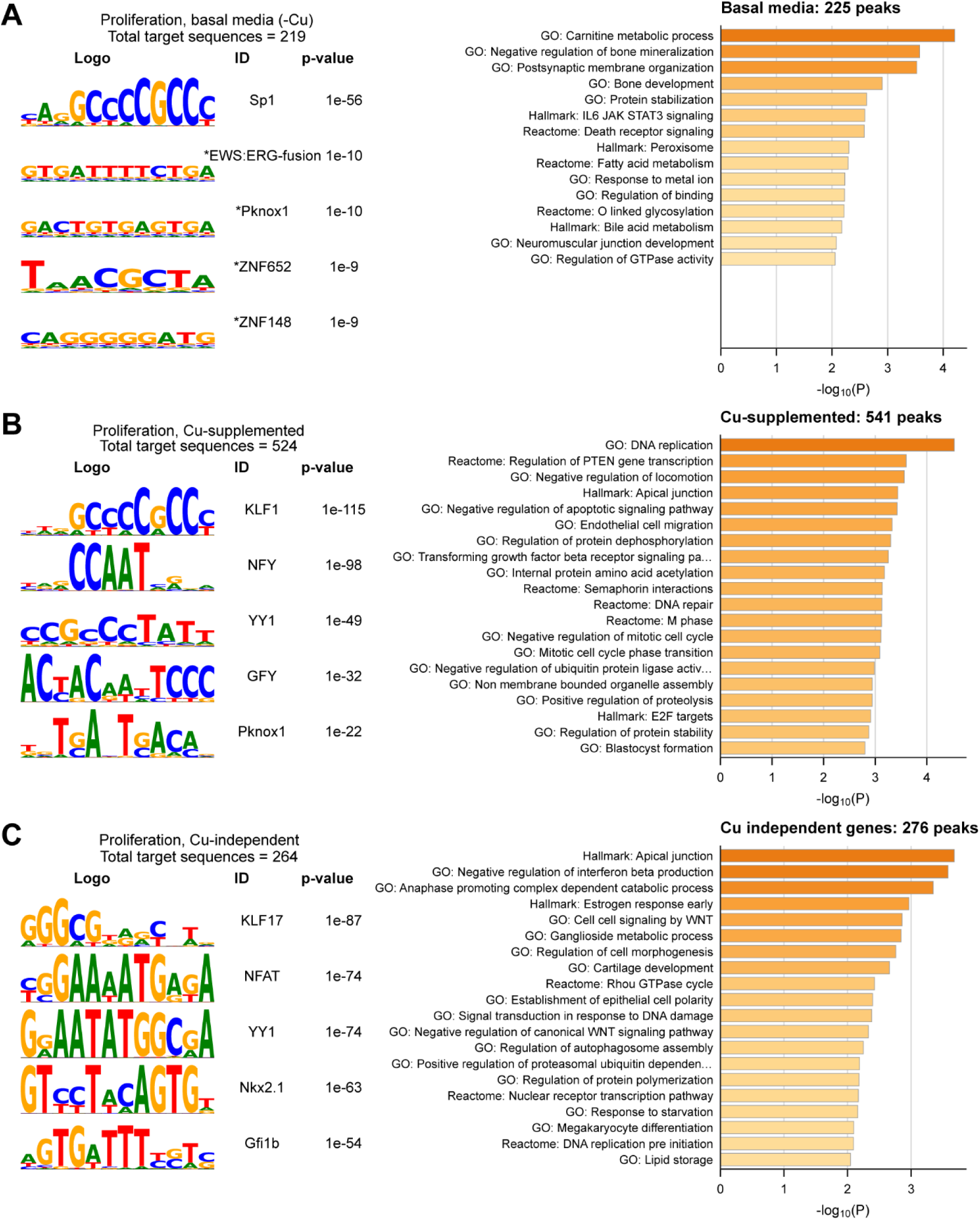
mCSRP2 chromatin binding increases with Cu supplementation in proliferating myoblasts. CUT&RUN analysis of mCSRP2 chromatin occupancy in proliferating primary myoblasts under basal and Cu-supplemented conditions. Transcription factor-binding motifs are shown in the left and enriched biological pathways in the right. **A.** Signatures associated with 225 mCSRP2-binding peaks detected exclusively under basal conditions (-Cu). **B.** Motif and pathway enrichment analyses of 541 mCSRP2-binding peaks unique to Cu-supplemented conditions (+Cu). **C**. Analysis of 276 mCSRP2-binding peaks shared between basal and Cu-supplemented conditions, representing Cu-independent occupancy. Motif enrichment significance is indicated by P values, and pathway enrichment is presented as -log_10_(P).

Under basal conditions, 225 mCSRP2-specific peaks were identified, with significant enrichment of Sp1 binding motifs (P = 1×10^-56^). Genes associated with these regions were enriched in carnitine and fatty-acid metabolism, protein stabilization, responses to metal ions, and IL-6-JAK-STAT3 signaling (**Fig. 6A**). In contrast, Cu supplementation was associated with 541 condition-specific mCSRP2 peaks enriched for KLF1, NFY, YY1, and PKNOX1 motifs. Genes associated with these regions were predominantly involved in DNA replication, mitotic cell cycle regulation, DNA repair, PTEN transcriptional regulation, and TGF-β signaling (**Fig. 6B**). Additionally, 276 mCSRP2 peaks were shared between basal and Cu-supplemented conditions, with enrichment of motifs associated with KLF17, NFAT, YY1, NKX2.1, and GFI1B. Genes associated with these Cu-independent regions were enriched in Wnt signaling, cell morphogenesis, apical junction organization, and anaphase-promoting complex-dependent protein degradation (**Fig. 6C**). Wnt signaling is of particular interest given its established functions in myoblast proliferation and myogenic commitment.

To further investigate the genomic association of mCSRP2 with genes involved in myoblast proliferation and myogenic commitment, we examined representative CUT&RUN tracks under basal and Cu-supplemented conditions (**Supp. Fig. 6)**. Cu supplementation was associated with increased mCSRP2 signal at discrete regions within the *Myod1* and *Wnt1* loci, which are involved in myogenic transcriptional regulation and developmental signaling. Similar changes were observed at loci associated with different stages of cell cycle progression, including *Ccnd1* (G1 progression), *Ccna2* (S-phase and G2/M progression), *Ccnb1* and *Cdk1* (G2/M transition), and *Cdkn1a* (cell cycle inhibition and withdrawal). Although the distribution and magnitude of these signals varied across loci, Cu supplementation generally resulted in more prominent, discrete peaks relative to basal conditions and the corresponding IgG controls. While these representative tracks do not establish statistically significant differential occupancy or direct transcriptional regulation, they suggest that Cu availability may influence the genomic association of mCSRP2 with genes involved in cell cycle control and myogenic commitment. These observations are consistent with the altered proliferation, cell cycle dynamics, and differentiation phenotypes observed in mCSRP2-depleted myoblasts, although the functional relevance of these genomic associations remains to be established.

### Integration of mCSRP2 occupancy and transcriptome data identifies Cu-responsive candidate target genes

To relate mCSRP2 occupancy to transcriptional regulation, we integrated the CUT&RUN and RNA-seq data from proliferating *mCsrp2* KO myoblasts (**Fig. 7A, Supp. Tables 7, 8**). Promoter proximal overlap analysis identified five KO responsive genes bound under basal conditions. *Uqcrq, Tvp23b*, and *Tmem256* were downregulated following *mCsrp2* KO, whereas *Ifngr1* and *Tbc1d10b* were upregulated. These genes are associated with mitochondrial respiration, intracellular membrane trafficking, and immune-related signaling. suggesting that mCSRP2 occupancy under basal culture conditions may contribute to the regulation of metabolic and cellular signaling processes.

**Figure 7.**
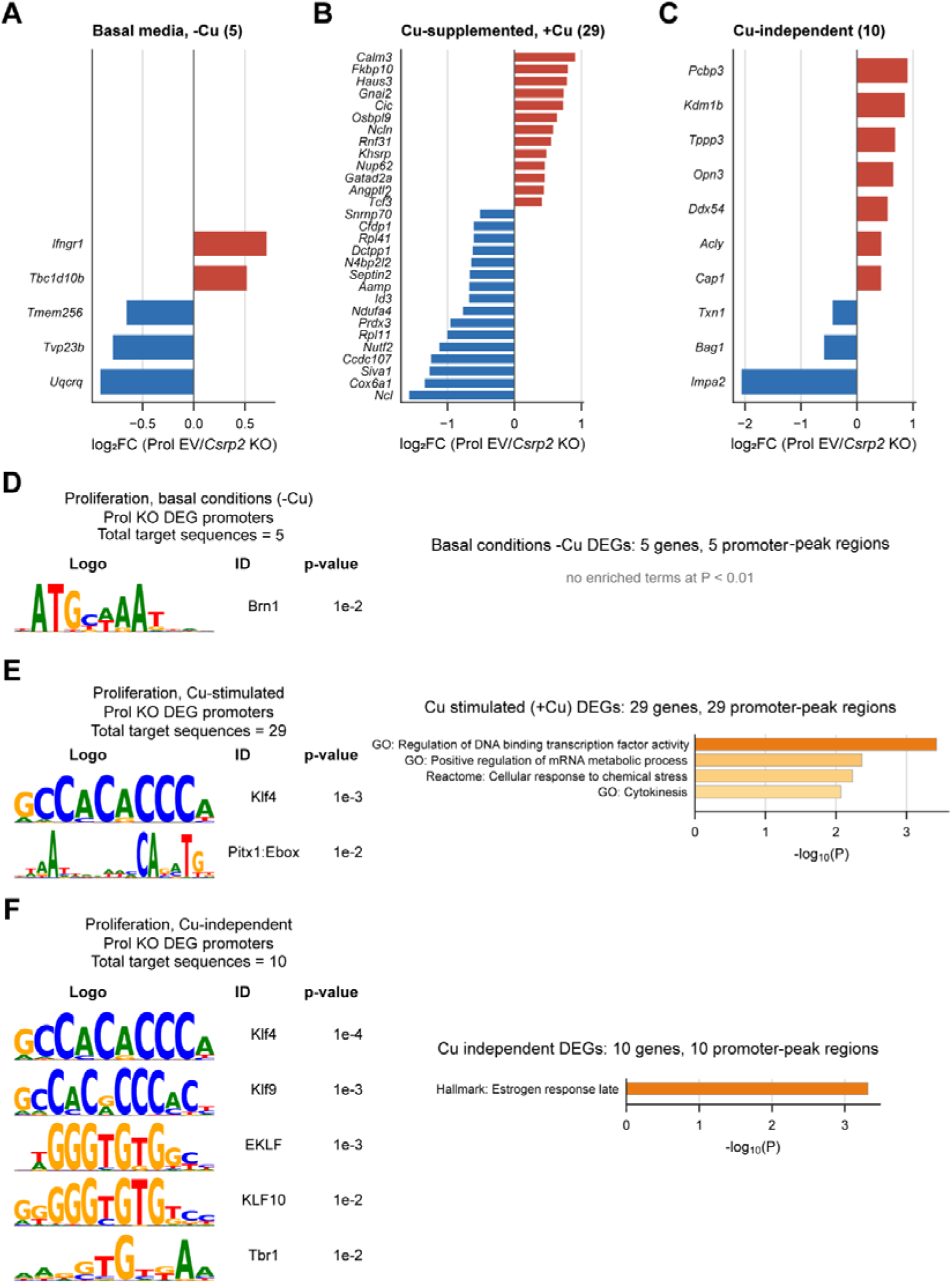
Integration of CUT&RUN and RNA-seq identifies Cu-responsive mCSRP2-associated transcriptional programs in proliferating primary myoblasts. Integrated analysis of mCSRP2 CUT&RUN peaks and RNA-seq data identified 44 DEGs associated with mCSRP2 promoter occupancy in proliferating primary myoblasts. (A-C). Log_2_ fold changes in the expression of genes associated with mCSRP2 promoter occupancy exclusively under basal conditions (A,-Cu; 5 genes), exclusively under Cu-supplemented conditions (B, +Cu; 29 genes), or under both conditions (**C**, Cu-independent; 10 genes). Log_2_ fold changes are expressed as EV/KO, with red and blue bars indicating decreased and increased expression, respectively, in *mCsrp2* knockout (KO) myoblasts relative to empty vector (EV) controls. (**D-F**). Transcription factor-binding motif and functional enrichment analyses of DEG-associated promoter regions occupied by mCSRP2 under basal (**D**), Cu-supplemented (**E**), or both conditions (**F**). Motif enrichment significance is indicated by P values, whereas functional enrichment significance is expressed as -log_10_(P).

In contrast, we identified 29 Cu-stimulated mCSRP2 targets (**Fig. 7B, Supp. Tables 7,8**). Downregulated genes (16) included *Ncl, Rpl11, Rpl41*, and *Snrnp70*, involved in ribosome biogenesis and RNA processing; *Cox6a1, Ndufa4*, and *Prdx3*, associated with mitochondrial respiration and oxidative stress responses; and *Id3, Siva1*, and *Septin2*, implicated in cell cycle regulation, apoptosis, and cytokinesis. Conversely, the 13 identified upregulated genes included *Calm3, Gnai2*, and *Tcf3*, involved in cellular signaling and transcriptional regulation; *Cic* and *Gatad2a*, associated with chromatin regulation; and *Fkbp10, Angptl2*, and *Haus3*, linked to protein folding, extracellular signaling, and mitotic spindle organization. These findings suggest that Cu supplementation is associated with mCSRP2 occupancy at genes involved in coordinating cellular metabolism, protein synthesis, and proliferative signaling.

Finally, 10 Cu-independent CSRP2-associated targets included *Impa2, Bag1*, and *Txn1*, which were downregulated following *mCsrp2* KO and participate in inositol metabolism, protein homeostasis, and redox regulation, respectively. Conversely, *Pcbp3, Tppp3, Ddx54, Kdm1b, Opn3, Acly*, and *Cap1* were upregulated, representing functions associated with RNA metabolism, epigenetic regulation, lipid metabolism, and cytoskeletal organization (**Fig. 7C, Supp. Tables 7,8**). These observations suggest that mCSRP2 may also participate in transcriptional regulatory networks that are maintained independently of Cu supplementation.

Collectively, these findings indicate that Cu availability influences the functional identity of mCSRP2-associated genomic targets, with a limited basal set and a broader Cu-stimulated network. The presence of both upregulated and downregulated genes following *mCsrp2* depletion suggests that this protein may contribute to context-dependent transcriptional activation and repression, potentially linking Cu availability to the regulation of cellular processes required for myoblast proliferation.

Motif enrichment analysis identified several transcription factor-associated motifs across the different groups. Under basal conditions (-Cu, **Fig. 7D**), a Brn1 (*Pou3f3*)-associated motif showed modest enrichment (P = 0.01). This gene encodes for a transcription factor implicated in developmental gene regulation and progenitor cell differentiation in other cellular systems (124–126). No additional significantly enriched functional categories were identified. Cu-stimulated regions exhibited enrichment of KLF4 (P = 0.001) and Pitx1 (P = 0.01) motifs, with functional annotations related to the regulation of DNA-binding transcription factor activity, mRNA metabolism, cellular responses to chemical stress, and cytokinesis (+Cu, **Fig. 7E**). Cu-independent regions exhibited enrichment of several KLF family motifs, including KLF4, KLF9, EKLF, and KLF10, and were associated with the hallmark late estrogen response signature (**Fig. 7F**). Together, these findings suggest that Cu availability influences CSRP2 occupancy at promoters of transcriptionally responsive genes, particularly those involved in gene regulation, stress adaptation, and cell cycle control. The recurrent enrichment of KLF-family motifs further suggests a potential functional association between mCSRP2 and KLF-mediated transcriptional regulatory networks in proliferating myoblasts.

### mCSRP2 deletion attenuates amino acid transport and stress responsive programs during myoblast differentiation

We then analyzed the impact of *mCsrp2* deletion on transcriptional regulation in differentiating myoblasts. Only 41 downregulated and 7 significantly upregulated genes were identified (**Supp Fig. 7A**). Several myogenic genes showed a decreased expression trend compared to EV control, however not all of these were significant (**Fig. 5A, Supp. Fig. 7A; Supp. Table 3**). Overall, the data suggested that *mCsrp2* depletion suppresses amino acid metabolism and stress responsive transcriptional programs during myoblast differentiation. Among the downregulated genes, *Fgf21* exhibited the most pronounced reduction, suggesting a substantial alteration in metabolic stress-associated signaling. Several genes encoding amino acid transporters, including *Slc7a5, Slc7a1, Slc3a2, Slc7a11, Slc1a4, Slc1a5*, and *Slc6a9*, were also downregulated. These transporters mediate the uptake and exchange of leucine, arginine, glutamine, and cystine, which support protein synthesis, nutrient sensing, and cellular redox homeostasis. Consistent with these changes, genes involved in amino acid biosynthesis and mitochondrial one-carbon metabolism, including *Asns, Mthfd2, Shmt2, Aldh1l2, Psph, Cth*, and *Sars1*, were downregulated. Furthermore, several genes associated with the integrated stress response, including *Atf3, Trib3, Nupr1, Sesn2, Chac1, Cebpg*, and *Stc2*, exhibited reduced expression, indicating coordinated attenuation of stress responsive transcriptional programs. Additional downregulated genes included *Phf10* and *Trim66*, associated with chromatin and transcriptional regulation; *Vegfa* and *Fbln5*, involved in angiogenic signaling and extracellular matrix organization; and *Vldlr, Gpat3*, and *Apobr*, associated with lipid metabolism and cellular homeostasis. *Xirp2*, which contributes to actin cytoskeletal organization and muscle structural integrity, was also reduced.

In contrast to the extensive downregulation observed, only a limited number of transcripts were upregulated, including *Timm10b, H2ax, Rnaseh2c, Atp5f1e, Gm10095, Rps23-ps1*, and *Gm15459*, which function in mitochondrial protein import, chromatin organization, nucleic acid metabolism, and mitochondrial ATP synthesis. Together, these data suggest that CSRP2 contributes to the transcriptional networks supporting metabolic homeostasis during myogenic differentiation.

Consistent with these findings, Gene Set Enrichment Analysis (**Supp Fig. 7B**) revealed reduced enrichment of the unfolded protein response (NES =-2.24), TNFα-NF-κB signaling (-2.09), mTORC1 signaling (-1.99), neutral amino-acid transport (-2.56), amino-acid import (-2.53), and folate metabolism (-2.03). Conversely, oxidative phosphorylation (NES = 2.44), reactive oxygen species-associated pathways (2.13), E2F targets (2.07), and mitochondrial electron transport were positively enriched.

To identify transcriptional regulators associated with these changes, we inferred transcription factor activity using DoRothEA regulons (**Supp Fig. 7C**). ATF4 exhibited the strongest reduction following *mCsrp2* KO (score =-19.4; adjusted P = 4 × 10^-81^), consistent with the coordinated downregulation of amino acid transporters and stress response genes. TEAD1 (-9.1), MEF2A (-6.1), ARID2 (-6.1), CREM (-5.6), and CEBPG (-5.6) activities were also reduced. Complementary pathway analysis identified reduced TGF-β, MAPK, VEGF, p53, hypoxia, and JAK-STAT signatures, whereas EGFR-associated activity increased (**Supp Fig. 7D**).

RNA-seq analysis validated the differentiation program of our experimental model by comparing the transcriptional profiles of proliferating and differentiating control EV primary myoblasts (**Supp. Fig. 8, Supp. Table 3**). This comparison revealed extensive transcriptional remodeling during differentiation, with 1,706 upregulated and 1,276 downregulated genes (**Supp. Fig. 8A**). GSEA confirmed robust activation of myogenic programs, including myoblast differentiation, myoblast fusion, myotube development, sarcomere organization, and skeletal muscle contraction (**Supp. Fig. 8B**). Hallmark analysis revealed significant enrichment of myogenesis, hypoxia, and metabolic adaptation-associated pathways, accompanied by reduced enrichment of E2F and MYC targets, G2/M checkpoint, and DNA repair signatures (**Supp. Fig. 8C**). Transcription factor activity analysis revealed increased inferred activities of MEF2A, TEAD1, and ATF4 during differentiation, accompanied by reduced activities of proliferation-associated regulators, including E2F4, E2F2, and MYC (**Supp. Fig. 8D**). This transition was also characterized by induction of *Atf3, Trib3, Fgf21*, and *Slc7a11*, genes involved in amino acid metabolism and cellular stress adaptation. Notably, these same genes were downregulated following *mCsrp2* knockout in differentiating myoblasts, together with reduced inferred ATF4, TEAD1, and MEF2A activities, indicating that mCSRP2 depletion attenuates metabolic and stress responsive transcriptional programs that are normally activated during myogenic differentiation.

### mCSRP2 chromatin occupancy declines during myoblast differentiation

To further investigate the chromatin associated functions of mCSRP2 during myogenesis, we performed CUT&RUN in differentiating primary myoblasts cultured for 24 h under insulin-containing conditions, in the absence of insulin and Cu supplementation, or with Cu supplementation (**Supp. Fig. 9, Supp. Table 9**). Genome-wide analyses revealed substantially fewer mCSRP2-associated peaks in differentiating cells compared with proliferating myoblasts, consistent with the reduced expression of mCSRP2 during differentiation (**Supp. Fig. 9A**). Specifically, 56 peaks were identified under insulin-containing conditions, 214 peaks without insulin or Cu supplementation, and 270 peaks following Cu supplementation, with 104 peaks shared between the latter two conditions (Supp. Fig. 9B). Motif enrichment analysis revealed distinct regulatory signatures across conditions. In the absence of insulin and Cu supplementation, enriched motifs included GATA3, PU.1, ONECUT3, GABPA, and SP2, whereas insulin-containing conditions showed enrichment of SOX1, LHX6, GSX2, THRB, and MafA motifs. Cu supplementation was associated with enrichment of GFI1, GABPA, ZNF263, GATA3, and ZNF675 motifs (**Supp. Fig. 9C**). Integration of CUT&RUN with RNA-seq data from differentiating *mCsrp2* KO myoblasts did not reveal a clear association between mCSRP2 occupancy and differentially expressed genes, suggesting an indirect regulatory role. These findings indicate that mCSRP2 exhibits substantially reduced chromatin occupancy during differentiation, with condition-specific motif enrichment but limited correspondence between detectable binding sites and transcriptional changes following *mCsrp2* depletion. This stage-dependent distribution suggests that mCSRP2 may have distinct chromatin-associated functions during myogenesis, with broader genomic occupancy during proliferation and limited or more selective transcriptional associations during differentiation.

### mCSRP2 accumulates in the nuclei of regenerating myofibers following cardiotoxin-induced Injury

To determine whether mCSRP2 is associated with skeletal muscle regeneration *in vivo*, we examined its expression and localization following cardiotoxin (CTX)-induced injury of the tibialis anterior (TA) muscle. TA muscles were injected with CTX and collected at 7 days post-injury (DPI), a time point characterized by active regeneration (**Fig. 8A**). Histological analysis confirmed extensive tissue remodeling in CTX-injured muscles from male mice compared with non-injured controls. H&E staining revealed the expected regenerative morphology, including smaller, centrally nucleated myofibers and increased cellularity within the injured regions (**Fig. 8B**). Sirius Red staining further demonstrated extracellular matrix remodeling and collagen deposition following CTX injury (**Fig. 8C**).

**Figure 8.**
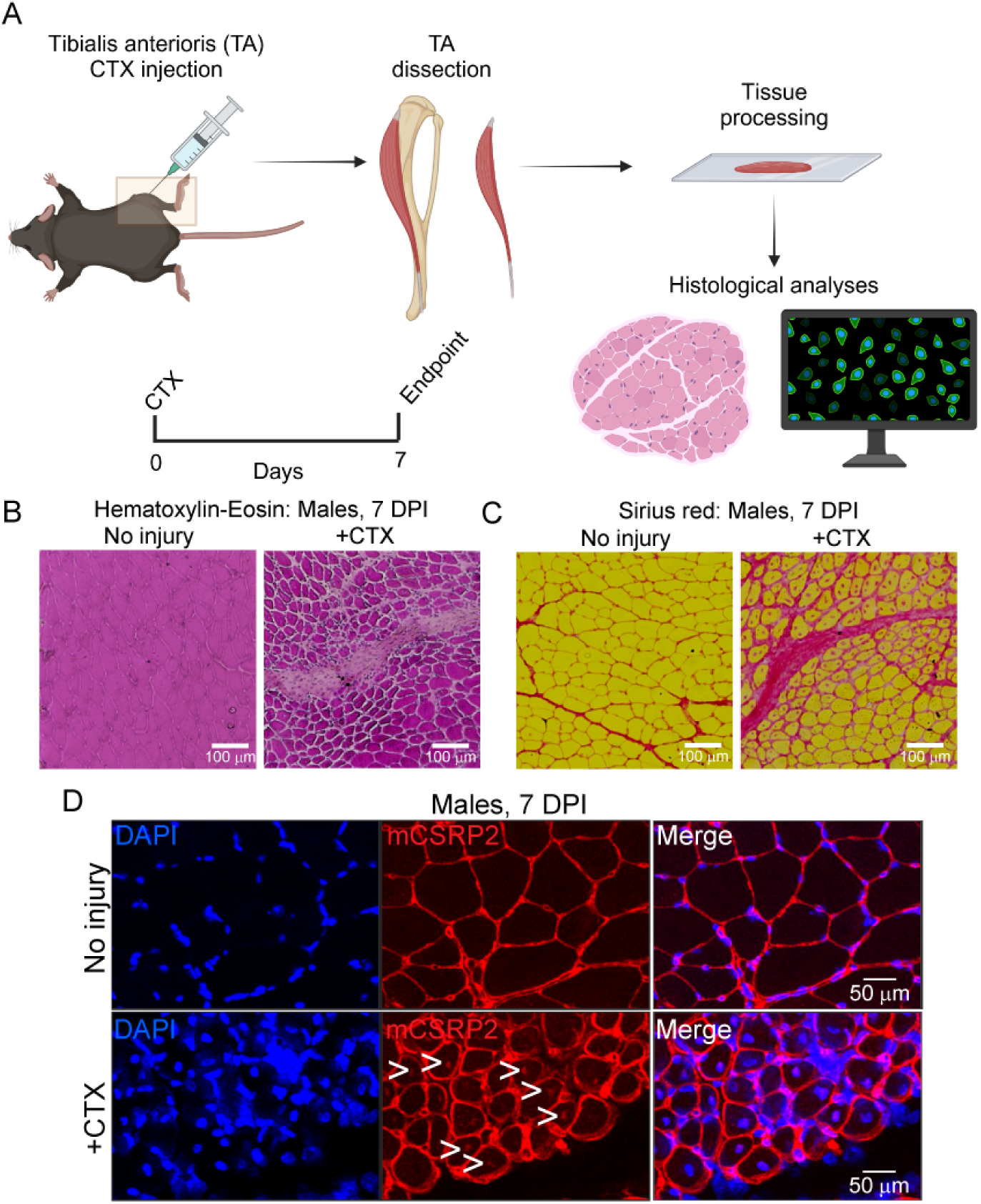
mCSRP2 localization is altered during skeletal muscle regeneration following cardiotoxin-induced injury. **A.** Schematic representation of the experimental design (created with BioRender). Tibialis anterior (TA) muscles of male mice were injured by cardiotoxin (CTX) injection and collected at 7 days post-injury (DPI); contralateral non-injured muscles were used as controls. **B.** Representative hematoxylin and eosin (H&E) staining of non-injured and CTX-injured TA muscles. Injured muscles display characteristic features of active regeneration, including increased cellularity and smaller regenerating myofibers with centrally located nuclei. **C.** Representative Sirius Red staining showing extracellular matrix remodeling and collagen deposition in non-injured and CTX-injured TA muscles. (**D, E)** Representative immunofluorescence images showing mCSRP2 localization in non-injured and regenerating TA muscles. In non-injured muscle, mCSRP2 is predominantly detected at the myofiber periphery, whereas CTX injury results in redistribution of mCSRP2, including the mCSRP2 signal associated with centrally located nuclei in regenerating myofibers. Arrowheads indicate representative regions of nuclear-associated mCSRP2 signal. Nuclei were visualized with DAPI. Scale bars are indicated in the images.

We next examined mCSRP2 localization by immunofluorescence. In non-injured TA muscle, mCSRP2 staining was predominantly associated with the periphery of mature myofibers, with relatively limited nuclear signal (**Fig. 8D**). In contrast, regenerating muscle at 7 DPI displayed a marked redistribution of mCSRP2. In injured TA muscle, mCSRP2 signal was detected in association with centrally located nuclei within regenerating myofibers (**Fig. 8D**, arrowheads), in addition to its presence around the fiber periphery. These findings indicate that mCSRP2 localization is dynamically altered during skeletal muscle regeneration and support a nuclear-associated role for mCSRP2 in regenerating myofibers, consistent with our *in vitro* findings implicating mCSRP2 in the transcriptional regulation of myogenic differentiation.

## DISCUSSION

### mCSRP2 is a Cu binding LIM domain protein that contributes to skeletal myogenesis

Our study identifies mCSRP2 as a high affinity Cu binding protein involved in skeletal myoblast proliferation, differentiation, and Cu homeostasis. By integrating biochemical, cellular, transcriptomic, and CUT&RUN analyses with an *in vivo* muscle injury model, we show that mCSRP2 contributes to distinct regulatory programs during myogenesis. In proliferating myoblasts, mCSRP2 regulates cell cycle progression and associates with chromatin regions involved in metabolism, transcriptional regulation, and proliferation, with Cu availability influencing its genomic occupancy. Although mCSRP2 expression and chromatin association decline during differentiation, its deletion impairs myotube formation and disrupts metabolic and stress-responsive transcriptional programs. These findings extend the emerging concept that Cu regulates skeletal muscle development through both metabolic processes and nuclear transcriptional networks (15–18, 127).

The CSRP family comprises three closely related LIM-domain proteins with established roles in muscle development. CSRP1 is expressed in smooth muscle-enriched tissues and interacts with α-actinin, suggesting a role in myofibrillar organization (128–130). CSRP3, also known as muscle LIM protein (MLP), contributes to striated muscle differentiation and architecture through interactions with myogenic transcription factors, including MyoD1, MRF4, and Myogenin (47, 129, 131–133). In contrast, CSRP2 functions in skeletal muscle remain less understood. Previous studies identified CSRP2 in cardiovascular and vascular smooth muscle tissues, where it localizes to nuclear and cytoplasmic compartments (47). Its promoter contains recognition sequences for MEF2, Sp1, GATA, and basic helix-loop-helix factors (48), and CSRP2 interacts with BRG1-containing mSWI/SNF complexes to facilitate serum response factor recruitment and chromatin remodeling (49). These observations support a potential role for CSRP2 as a chromatin-associated transcriptional cofactor rather than a conventional sequence-specific DNA binding protein.

### High-affinity Cu binding suggests additional regulatory roles for mCSRP2

Our biochemical analyses demonstrate that recombinant hsCSRP2 binds Cu with high affinity, expanding its previously established Zn binding properties (45, 46). hsCSRP2 accommodated up to four Cu ions per monomer, with an estimated Cu⁺ dissociation constant of 4.17×10^-16^ M under the experimental conditions, comparable to other high-affinity Cu binding proteins (17, 76–78, 121–123). Both Cu and Zn increased resistance to limited trypsin proteolysis, with Cu providing greater protection, suggesting that metal coordination influences protein stability and potentially its interactions with regulatory partners. LIM domains contain conserved cysteine and histidine residues that coordinate Zn and mediate protein-protein interactions (45, 46). Our findings suggest that these domains can also accommodate Cu, potentially influencing hsCSRP2 conformation or interaction specificity. However, the relative physiological occupancy of CSRP2 by Cu and Zn, and whether Cu replaces Zn at conserved coordination sites, remain unknown. Additional structural and cellular studies are therefore needed to establish the functional consequences of Cu binding. Together with our previous identification of Cu-responsive regulators, including MTF1 and CRIP2, these findings support a broader network of metal binding proteins connecting Cu availability with myogenic transcriptional regulation (16, 79, 127).

### CSRP2 regulates cell cycle progression and myoblast proliferation

One of the principal findings of this study is that mCSRP2 negatively regulates primary myoblast proliferation. mCSRP2 was most abundant in proliferating cells, whereas its deletion increased proliferation and accelerated cell cycle progression following nocodazole synchronization. Cell cycle withdrawal is essential for terminal myogenic differentiation and requires coordinated regulation of cyclin-dependent kinases, RB-E2F signaling, and Wnt pathways (134–136). The accelerated cell cycle progression and incomplete withdrawal observed in mCsrp2-deficient myoblasts may therefore contribute to their impaired differentiation. These observations are consistent with studies linking CSRP2 to proliferative regulation in colorectal cancer, head and neck squamous cell carcinoma, acute myeloid leukemia, and prostate cancer (137–140). However, its effects vary across cellular contexts, suggesting that CSRP2 functions within tissue-specific regulatory networks rather than as a universal inhibitor of proliferation.

RNA-seq analyses further supported this role, revealing enrichment of proliferative signaling pathways accompanied by reduced myogenic, oxidative phosphorylation, mitochondrial electron transport, and protein translation signatures. Inferred transcription factor activities were also altered, including increased MAZ, KLF9, and GABPA and reduced ZFP263 and ZBTB7A activities. These changes are consistent with the proliferation phenotype and suggest that mCSRP2 contributes to the balance between proliferative expansion and maintenance of myogenic and metabolic transcriptional programs.

### Cu availability influences mCSRP2 chromatin occupancy and transcriptional networks during proliferation

CUT&RUN analyses revealed that mCSRP2 associates with chromatin in proliferating myoblasts and that Cu supplementation alters its genomic occupancy. We identified 225 peaks exclusive to basal conditions, 541 exclusive to Cu-supplemented conditions, and 276 shared regions. Basal-specific peaks were associated primarily with fatty acid and carnitine metabolism, protein stabilization, and cellular signaling, whereas Cu-specific regions were enriched near genes involved in DNA replication, mitotic regulation, DNA repair, and transcriptional control. Shared regions were associated with Wnt signaling, morphogenesis, and cellular organization. These findings suggest that Cu availability influences mCSRP2-associated chromatin landscapes and their potential regulatory functions. Motif enrichment identified recognition sequences for Sp/KLF, NFY, YY1, and other transcription factor families. Sp/KLF proteins participate in cell cycle regulation, metabolism, and muscle development (141–148), while Sp1 has previously been characterized as Cu-responsive (18, 40). Although these observations suggest potential regulatory partnerships, motif enrichment does not establish direct physical interactions with mCSRP2.

Integration of CUT&RUN and RNA-seq identified 44 differentially expressed genes associated with mCSRP2 promoter occupancy. Five genes were associated with basal-specific occupancy, 29 with Cu-specific occupancy, and 10 with shared regions. These genes participate in mitochondrial metabolism, ribosome biogenesis, cell cycle regulation, RNA processing, and transcriptional control, including *Ncl, Cox6a1, Prdx3, Id3,* and *Tcf3*. Both increased and decreased transcript abundance following *mCsrp2* deletion suggest context-dependent regulatory effects. Cu-specific promoter regions were enriched for KLF4 and Pitx1 motifs, whereas shared regions contained motifs associated with KLF4, KLF9, EKLF, and KLF10 (147, 148).

Among the Cu-stimulated mCSRP2-associated targets, the opposing changes in Id3 and Tcf3 expression are particularly intriguing given their roles in myogenic transcriptional regulation. ID proteins negatively regulate myogenesis by sequestering E proteins, thereby preventing the formation of transcriptionally active MyoD1-E-protein heterodimers. The concomitant downregulation of Id3 and upregulation of Tcf3, which encodes the E-protein E2A, would therefore be expected to favor MyoD1-dependent transcriptional activity. However, despite this potentially permissive transcriptional environment, mCSRP2-depleted myoblasts exhibit increased proliferation, impaired cell cycle withdrawal, and defective differentiation. This apparent discrepancy suggests that the loss of mCSRP2 disrupts the coordination between cell cycle progression and the activation of the myogenic transcriptional program. Thus, Cu-responsive mCSRP2 occupancy at the Id3 and Tcf3 promoters may represent a regulatory mechanism linking Cu availability to the balance between myoblast proliferation and differentiation.

Collectively, these findings support a model in which mCSRP2 participates in Cu-responsive chromatin-associated regulatory networks during myoblast proliferation. Given its previously described interaction with BRG1 (49), mCSRP2 may facilitate transcriptional complex assembly or chromatin remodeling. Nevertheless, promoter occupancy and differential expression do not establish direct regulation, and whether Cu binding modifies mCSRP2 recruitment or its interactions with chromatin-associated proteins remains unresolved.

### mCSRP2 contributes to myoblast differentiation and metabolic adaptation

Despite declining expression during differentiation, mCSRP2 is required for efficient myotube formation. *mCsrp2*-deficient myoblasts exhibited altered myogenin and myosin heavy chain expression patterns, abnormal cellular organization, and a modest but statistically significant reduction in fusion. These defects may partly reflect incomplete cell cycle withdrawal, although transcriptomic analyses also revealed changes in metabolic and stress-adaptive programs required for differentiation (134–136).

RNA-seq identified 48 differentially expressed genes in differentiating *mCsrp2* KO myoblasts, including 41 downregulated and seven upregulated genes. The most pronounced reduction involved *Fgf21*, encoding a stress-responsive myokine implicated in metabolic adaptation and skeletal muscle differentiation. FGF21 and its coreceptor β-Klotho increase during myoblast differentiation, while MyoD1 promotes *Fgf21* transcription (149). FGF21 has also been implicated in cell cycle withdrawal, myogenesis, and muscle regeneration (150, 151). Its expression can be induced by mitochondrial dysfunction and stress-responsive pathways involving p38 MAPK, ATF2, and ATF4, and it contributes to glucose metabolism and mitochondrial adaptation (152, 153). Thus, reduced *Fgf21* expression may contribute to the impaired differentiation and metabolic adaptation observed following CSRP2 deletion.

Additional downregulated genes included amino acid transporters (*Slc7a5, Slc7a1, Slc3a2, Slc7a11, Slc1a4,* and *Slc1a5*), amino acid biosynthesis and one-carbon metabolism genes (*Asns, Mthfd2, Shmt2, Aldh1l2, Psph,* and *Cth*), and stress-responsive regulators (*Atf3, Trib3, Nupr1, Sesn2, Chac1, Cebpg,* and *Stc2*). These changes suggest impaired coordination of nutrient transport, biosynthetic metabolism, redox homeostasis, and integrated stress response programs. Consistently, GSEA revealed reduced unfolded protein response, mTORC1 signaling, amino acid transport, and folate metabolism signatures, alongside increased oxidative phosphorylation, reactive oxygen species, mitochondrial electron transport, and E2F-associated signatures. Rather than indicating uniform metabolic suppression, these changes suggest an altered balance between mitochondrial activity and nutrient-responsive adaptation.

Transcription factor activity inference identified ATF4 as the most strongly reduced regulator in differentiating *mCsrp2* KO myoblasts, consistent with decreased expression of several ATF4-associated genes, including *Fgf21, Asns, Slc7a11, Trib3,* and *Atf3*. Comparisons of proliferating and differentiating control EV cells further demonstrated that normal differentiation involves increased inferred ATF4, TEAD1, and MEF2A activities, together with activation of myogenic and stress-adaptive programs. Their attenuation following mCSRP2 deletion suggests that this protein contributes to transcriptional networks supporting differentiation. MEF2 proteins regulate muscle-specific gene expression (154, 155), whereas TEAD factors participate in developmental, architectural, and mechanosensitive transcriptional responses (156). However, inferred transcription factor activities reflect coordinated target-gene expression rather than direct measurements of protein activation. Whether mCSRP2 directly influences ATF4, TEAD1, or MEF2A or acts through upstream metabolic and signaling pathways requires further investigation.

### Stage-dependent chromatin occupancy suggests distinct regulatory roles for mCSRP2

A notable difference between myogenic stages was the substantial reduction in mCSRP2 chromatin occupancy during differentiation, consistent with its decreased protein abundance. Differentiating cells also exhibited distinct motif signatures, including GATA-, GABPA-, and SP2-associated elements. Unlike proliferating myoblasts, integration of differentiating-cell CUT&RUN and RNA-seq datasets revealed limited correspondence between mCSRP2 occupancy and differentially expressed genes. These findings suggest developmental stage-dependent regulatory mechanisms. During proliferation, abundant nuclear mCSRP2 may support broader chromatin-associated interactions, whereas its reduced abundance during differentiation may favor more selective or indirect functions. The decrease of ATF4-associated transcriptional programs despite limited detectable promoter occupancy is consistent with indirect regulation, although transient interactions, distal regulatory elements, or experimental detection limits cannot be excluded. Thus, the affected metabolic and stress-responsive genes cannot currently be classified as direct mCSRP2 transcriptional targets.

### mCSRP2 contributes to cellular Cu homeostasis

*mCsrp2* deletion increased intracellular Cu accumulation in proliferating myoblasts under basal and Cu-supplemented conditions and in differentiating cells exposed to insulin. These findings suggest that this protein may contribute directly or indirectly to cellular Cu homeostasis. Cu availability is essential for mitochondrial respiration, antioxidant defense, extracellular matrix maturation, and muscle development (15–17, 43, 50, 127, 157–159). Our previous studies demonstrated roles for MTF1-dependent transcriptional regulation and mitochondrial Cu delivery through SLC25A3/PiC2 in myogenesis (15, 16, 158, 159), while ATP7A-dependent Cu distribution supports the metallation of secretory pathway enzymes required for myotube formation (160–163). It is plausible that mCSRP2 may contribute to this network through intracellular Cu binding, metal redistribution, or transcriptional regulation of Cu transport and stress response pathways. However, its physiological contribution to Cu buffering remains unknown. Furthermore, total cellular Cu measurements cannot distinguish between subcellular compartments or establish whether increased Cu reflects altered uptake, export, redistribution, or secondary metabolic changes. Studies examining Cu compartmentalization and transporter activity are necessary to define mCSRP2-dependent mechanisms of cuprostasis.

### Nuclear mCSRP2 is associated with regenerating myofibers following injury

Our *in vivo* observations connect mCSRP2 expression with skeletal muscle regeneration. Following CTX-induced injury, regenerating tibialis anterior muscles exhibited prominent CSRP2 staining associated with centrally located myonuclei in male mice. Because regeneration requires satellite-cell activation, proliferation, cell cycle withdrawal, differentiation, and fusion (164–166), this nuclear-associated localization is consistent with the regulatory functions identified in primary myoblasts. Nevertheless, these observations establish an association between mCSRP2 localization and regeneration rather than a direct functional requirement *in vivo*. Additional studies are needed to determine whether mCSRP2 deficiency affects regenerative efficiency, myofiber maturation, or functional recovery following injury and whether its chromatin-associated and metabolic functions contribute to tissue repair.

## CONCLUSIONS

Our findings identify CSRP2 as a high-affinity Cu binding protein that contributes to the coordination of myoblast proliferation, differentiation, and cellular Cu homeostasis. mCSRP2 exhibits Cu-responsive chromatin occupancy during proliferation and supports metabolic and stress-adaptive transcriptional programs during differentiation. Its nuclear-associated localization in injured muscle further suggests potential contributions to regeneration. These results expand our understanding of Cu binding proteins in skeletal muscle biology and establish a foundation for investigating how metal coordination influences mCSRP2-dependent transcriptional regulation and muscle regeneration.

## DATA AVAILABILITY

Genomic data sets have been deposited in the Gene Expression Omnibus (GEO) accession no. GSE252162 (17) and GSE252620.

## AUTHOR CONTRIBUTIONS

Jaime Carrazco-Carrillo: Investigation; Formal analysis; Visualization; Writing-review and editing

Anand Parikh: Investigation; Formal analysis; Writing-original draft, Writing-review and editing

Monserrat Olea-Flores: Investigation; Writing-review and editing

Arpie Bakhshian: Investigation; Formal analysis; Writing-review and editing

David C. Klein: Data curation; Formal analysis; Investigation; Visualization; Writing-review and editing

Antonio Rivera: Investigation; Writing-review and editing

Natalie O’Neaill: Investigation; Writing-review and editing

Lorena Novoa-Aponte: Data curation; Formal analysis; Investigation; Visualization; Validation; Writing-review and editing

Anthony N. Imbalzano: Formal analysis, Writing-review and editing

Antonio Lanzirotti: Investigation; Methodology; Writing-review and editing

Juan G. Navea: Data curation; Formal analysis; Investigation; Methodology; Writing-review and editing;

Funding acquisition; Supervision

Crysten Blaby-Haas: Formal analysis; Investigation; Visualization; Methodology; Writing-review and editing; Funding acquisition

Sarah J. Hainer: Data curation; Formal analysis; Investigation; Visualization; Methodology; Writing-review and editing; Funding acquisition; Supervision

Teresita Padilla-Benavides: Conceptualization; Data curation; Formal analysis; Investigation; Visualization; Methodology; Writing original draft, review and editing; Project administration; Funding acquisition; Supervision

## Supporting information

Carrazco-Carrillo. Supp. Table 2.

Carrazco-Carrillo. Supp. Table 3

Carrazco-Carrillo. Supp. Table 4

Carrazco-Carrillo. Supp. Table 5

Carrazco-Carrillo. Supp. Table 6

Carrazco-Carrillo. Supp. Table 7

Carrazco-Carrillo. Supp. Table 8

## ACKNOWLEDGEMENTS

This work was supported by NIH grants NIAMS-2R01AR077578 (to T.P.-B.), and R35GM133732 (to S.J.H). J.G.N is supported by the Henry Dreyfus Teacher-Scholar Awards Program. This project used the Illumina NextSeq2000 available at the University of Pittsburgh Health Sciences Sequencing Core at UPMC Children’s Hospital of Pittsburgh for sequencing, with special thanks to its director, William MacDonald. Part of the research was supported by the University of Pittsburgh Center for Research Computing, RRID:SCR_022735, through the resources provided. Specifically, this work used the HTC cluster, which is supported by NIH award number S10OD028483. Portions of this work were performed at GeoSoilEnviroCARS (The University of Chicago, Sector 13), Advanced Photon Source (APS), Argonne National Laboratory. GeoSoilEnviroCARS was supported by the National Science Foundation – Earth Sciences (EAR – 1634415). This research used resources of the Advanced Photon Source a U.S. Department of Energy (DOE) Office of Science User Facility operated for the DOE Office of Science by Argonne National Laboratory under Contract No. DE-AC02-06CH11357. Work at the Molecular Foundry was supported by the Office of Science, Office of Basic Energy Sciences of the U.S. Department of Energy under Contract No. DE-AC02-05CH11231 (CEB-H). A.R. was supported by the Ronald E. McNair Program Post-Baccalaureate Achievement Program at Wesleyan University. The authors are thankful to Dr. Pablo Reyes-Gutierrez, Dr. Rafael Pimenta and Dr. Sera Brown for their technical assistance.

