## Supplemental figures for "Cysteine and Glycine Rich Protein 2 is a copper-binding regulator of myoblast proliferation and skeletal muscle regeneration"

^3^ Department of Biological Sciences. University of Pittsburgh, Pittsburgh, PA. USA

^4^ Chemistry Department. Skidmore College, Saratoga Springs New York, 12866. USA

^5^ Department of Physiology, Pharmacology and Therapeutics, Johns Hopkins University School of Medicine, Baltimore, MD 21205. USA

^6^ Center for Advanced Radiation Sources, The University of Chicago, Lemont, IL 60439. USA

^7^ Molecular Foundry, Lawrence Berkeley National Laboratory, Berkeley, CA, USA & DOE Joint Genome Institute, Lawrence Berkeley National Laboratory, Berkeley, CA. USA

^&^ Equal contributions

^$^ Current affiliation: Gilbert S. Omenn Department of Computational Biology and Bioinformatics at the University of Michigan Medical School

^#^ Current affiliation: Geisel School of Medicine at Dartmouth, Hanover, NH, 03755. USA

^%^ Current affiliation: Department of Pharmaceutical Chemistry, University of California, San Francisco, CA, 94158. USA

^*^Correspondence: T.P.-B. [tpadillabena@wesleyan.edu](mailto:tpadillabena@wesleyan.edu)

**SUPPLEMENTARY INFORMATION**

**List of supplementary materials**

**Supplementary figures**

**Supplementary Fig. 1.** Phylogenetic reconstruction of CSRP-like proteins.

**Supplementary Fig. 2.** Sequence similarity network of CSRP and similar proteins.

**Supplementary Fig. 3.** Reconstitution with hCSRP2 restores the proliferation defect in CSRP2-KO primary myoblasts.

**Supplemental Figure 4.** Transcriptomic analyses reveal altered gene expression and regulatory programs in proliferating *mCsrp2* KO primary myoblasts.

**Supplementary Figure 5.** mCSRP2 chromatin occupancy in proliferating myoblasts.

**Supplementary figure 6.** mCsrp2 binds to promoter regions of cell cycle-related genes in proliferating myoblasts.

**Supplemental Figure 7.** *mCsrp2* depletion alters amino acid metabolism, stress-responsive signaling, and myogenic transcriptional programs in differentiating primary myoblasts.

**Supplementary Figure 8.** Transcriptomic analyses confirm activation of myogenic differentiation programs in control primary myoblasts.

**Supplementary Figure 9.** mCSRP2 exhibits reduced chromatin occupancy during myoblast differentiation.

**Supplementary tables:**

**Supplementary Table 1.** List of primers used in this study.

**Supplementary Table 2.** Sequences for phylogenetic analysis

**Supplementary Table 3.** RNAseq DEG all

**Supplementary Table 4.** RNAseq GO pathways GSEA

**Supplementary Table 5.** CUT&RUN proliferation only peaks nearest genes

**Supplementary Table 6.** CUT&RUN proliferation only peaks GO enrichment

**Supplementary Table 7.** CUT&RUNxRNAseq merged genes

**Supplementary Table 8.** CUT&RUNxRNAseq merged categories

**Supplementary Table 9.** CUT&RUN differentiation only peaks

**SUPPLEMENTARY FIGURES**

**Supplementary Figure 1**

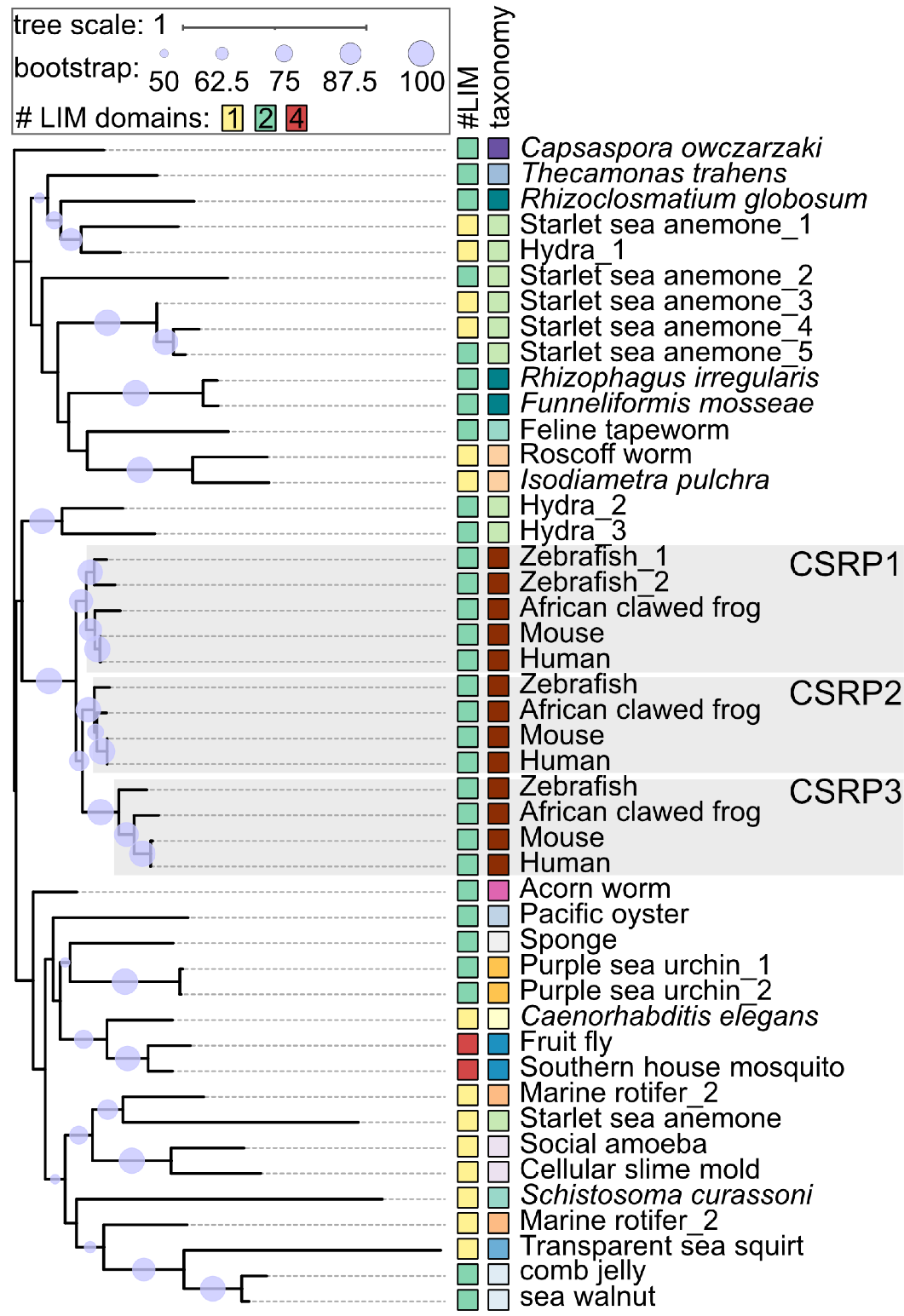

**Supplementary Figure 1. Phylogenetic reconstruction of CSRP-like proteins.** Bootstrap values above 50 are shown as purple circles according to the key. The number of identified LIM domains for each included protein are represented as a colored box according to the key. Taxonomy is given according to the key in panel B. Protein IDs and scientific names of organisms can be found in **supplemental table 1**.

**Supplementary figure 2**

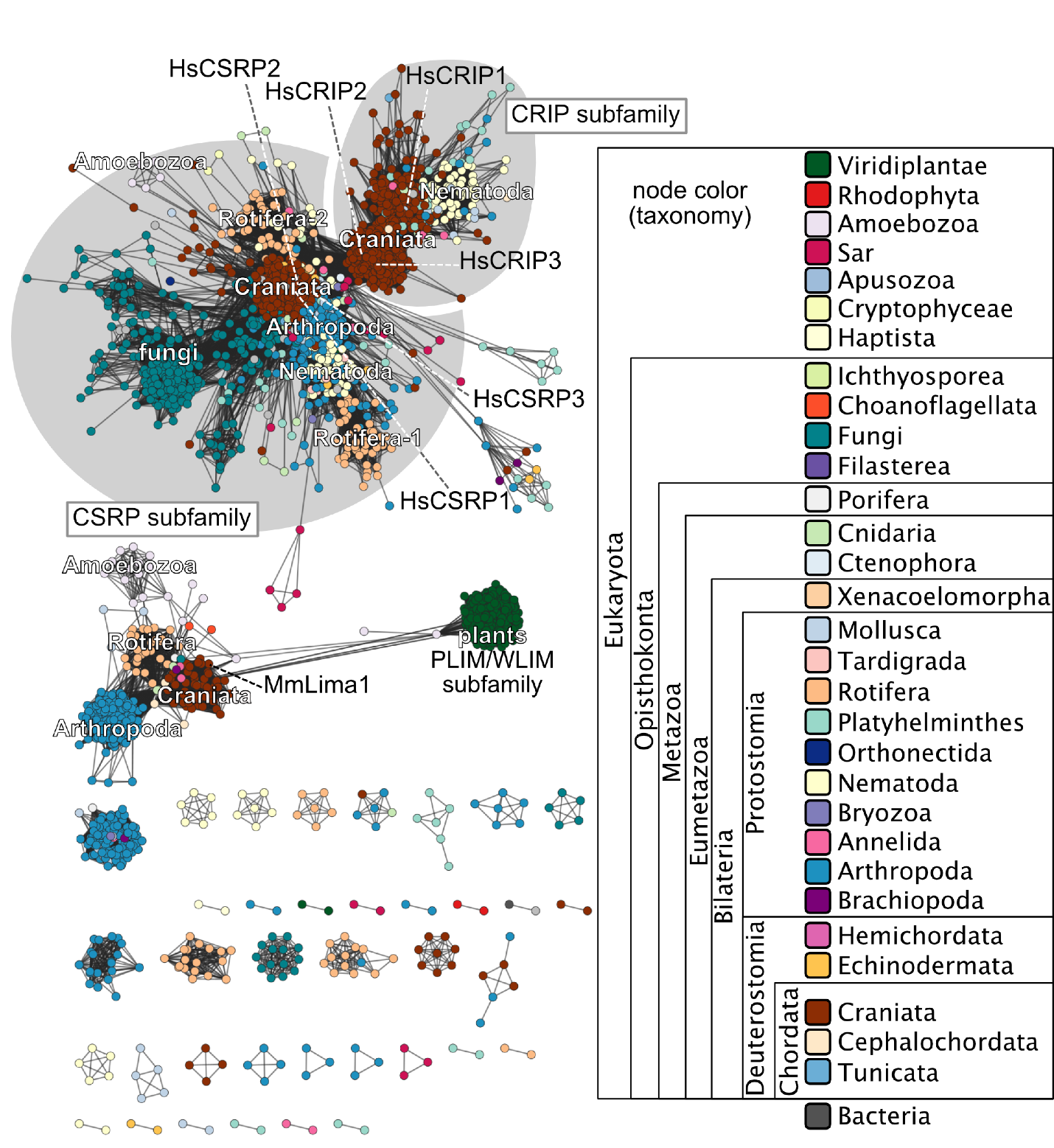

**Supplementary figure 2. Sequence similarity network of CSRP and similar proteins.** The location of nodes representing human CSRP and CRIP proteins are indicated with a dotted line and labeled. The distinct CSRP and CRIP subfamilies are indicated with grey shading and labeled. The nodes are colored by taxonomy according to the key on the right. The location of abundant taxonomic labels is also given.

**Supplementary figure 3**

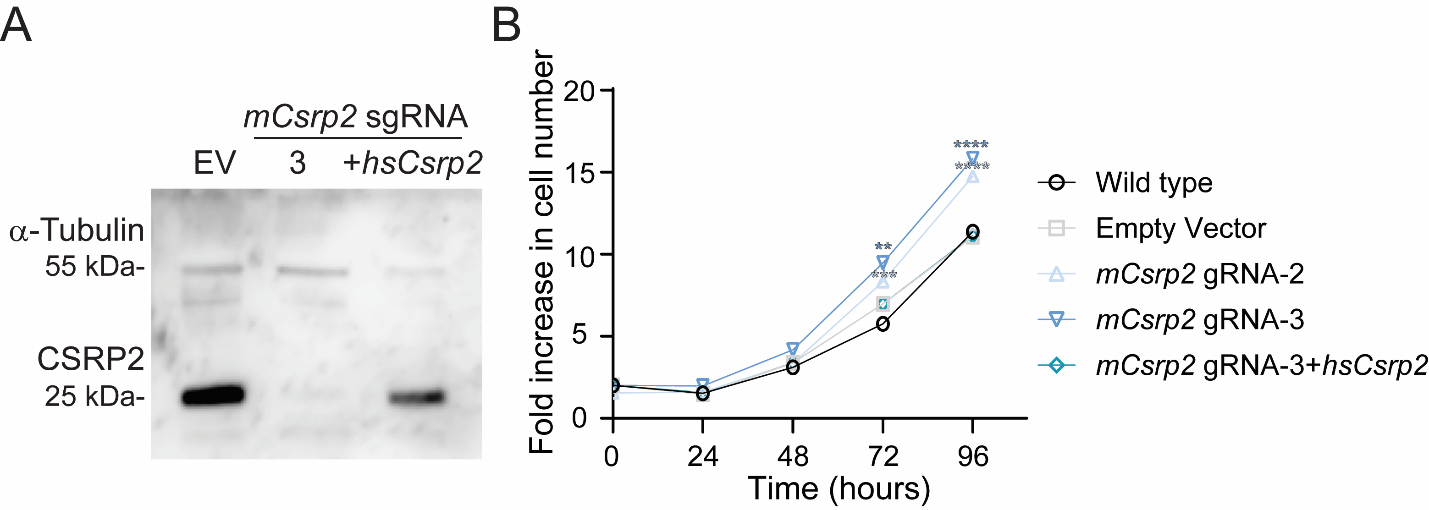

**Supplementary Fig. 3. Reconstitution with *hsCSRP2* restores the proliferation defect in CSRP2-KO primary myoblasts. (A)** Representative western blot showing CSRP2 expression in empty vector (EV), *mCsrp2*-KO gRNA-3 and *hsCsrp2*-reconstituted primary myoblasts. **(B)** Growth curves showing restoration of the proliferative capacity of KO primary myoblasts following reconstitution with hsCSRP2.

**Supplementary figure 4**

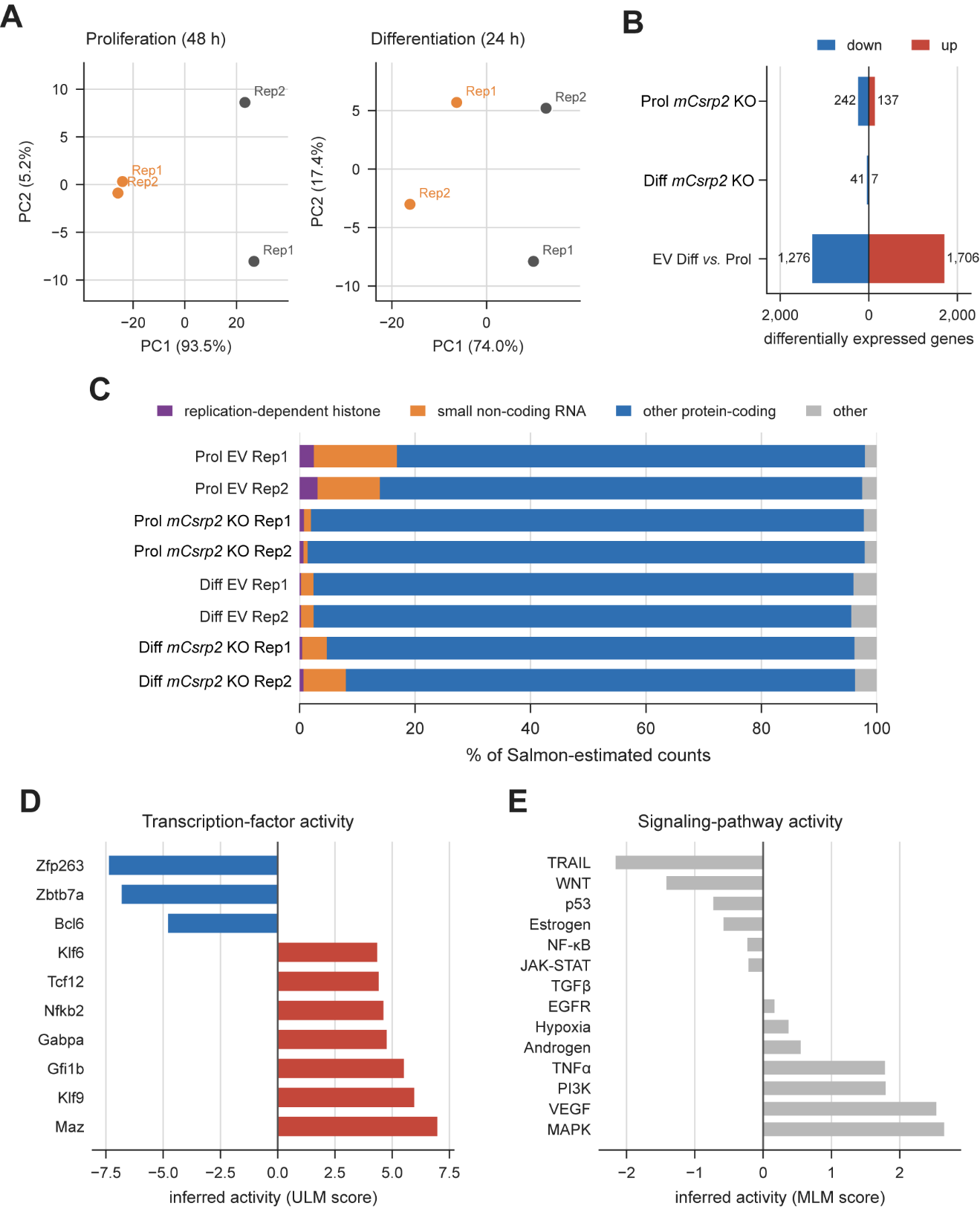

**Supplemental Figure 4. Transcriptomic analyses reveal altered gene expression and regulatory programs in proliferating *mCsrp2* KO primary myoblasts.** RNA-seq analyses comparing proliferating control empty vector (EV) and *mCsrp2* knockout (KO) primary myoblasts, with additional comparisons of differentiating cells. **(A)** Principal component analysis (PCA) of RNA-seq data from proliferating (48 h) and differentiating (24 h) EV and *mCsrp2* KO myoblasts. Each point represents an independent biological replicate (n = 2 per condition). **(B)** Number of differentially expressed genes identified in proliferating and differentiating control (EV) and *mCsrp2* myoblasts and proliferating *vs.* differentiating control myoblasts. Differentially expressed genes were defined by adjusted P < 0.05 and |log_2_ fold change| ≥ 1. **(C)** Distribution of Salmon-estimated transcript counts across RNA biotypes in individual libraries, including replication-dependent histone transcripts (purple), small non-coding RNAs (orange), other protein-coding transcripts (blue), and other transcripts (gray). **(D)** Transcription-factor activity inferred using DoRothEA regulons and a univariate linear model (ULM) in proliferating *mCsrp2* KO relative to EV myoblasts. **(E)** Signaling-pathway activity inferred using PROGENy and a multivariate linear model (MLM), showing estimated changes in cell signaling. Gray bars indicate pathways without statistically significant changes. Positive and negative activity scores indicate increased and decreased inferred regulatory activity, respectively, in *mCsrp2* KO relative to EV cells.

**Supplementary figure 5**

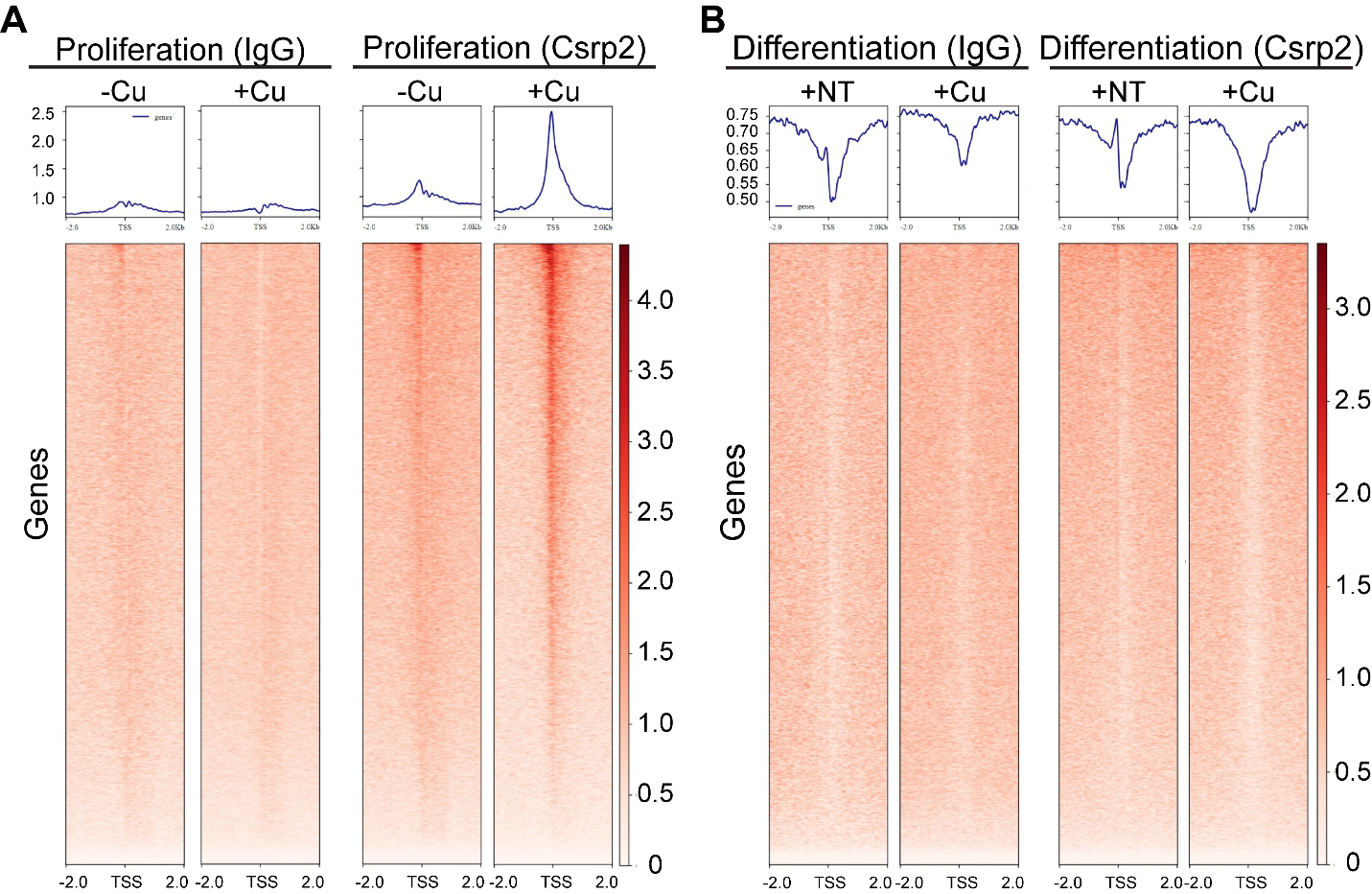

**Supplementary Figure 5. mCSRP2 chromatin occupancy in proliferating myoblasts. (A)** CUT&RUN signal profiles and heatmaps showing mCSRP2 chromatin occupancy around transcription start sites (TSSs) in differentiating primary myoblasts cultured under proliferation conditions in basal culture media (-Cu) or Cu-supplemented (+Cu) conditions for 48 h. IgG controls are shown for comparison. Signal intensity is represented by the color scale, and profiles extend ±2 kb from the TSS.

**Supplementary figure 6**

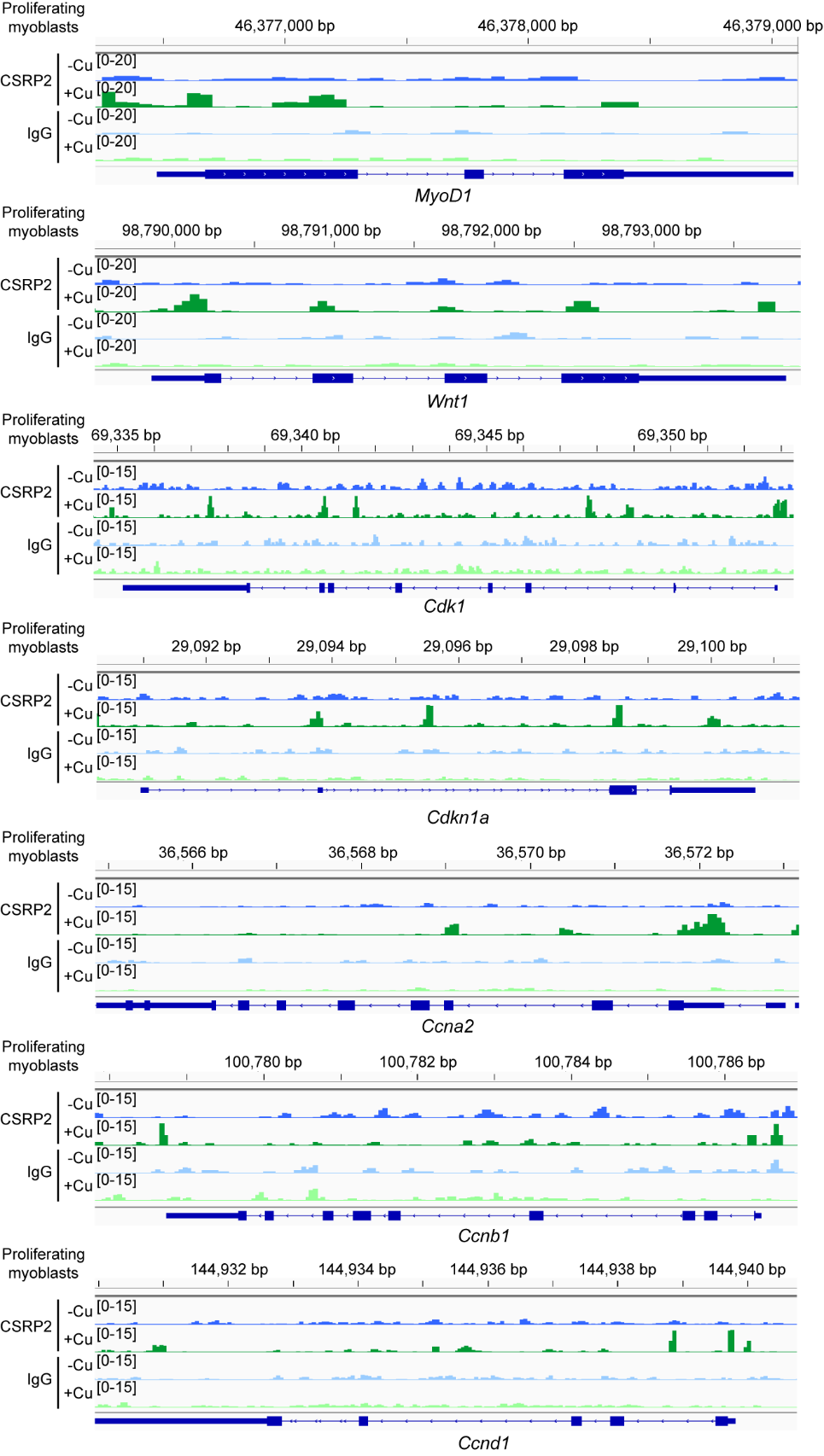

**Supplementary figure 6. mCSRP2 binds to promoter regions of cell cycle-related genes in proliferating myoblasts.** Representative mCSRP2 CUT&RUN tracks in proliferating WT primary myoblasts. Genome browser tracks show mCSRP2 occupancy at the promoter regions of genes involved in cell-cycle regulation, supporting a direct role for mCSRP2 in the transcriptional control of cell-cycle-associated genes in proliferating myoblasts.

**Supplementary figure 7**

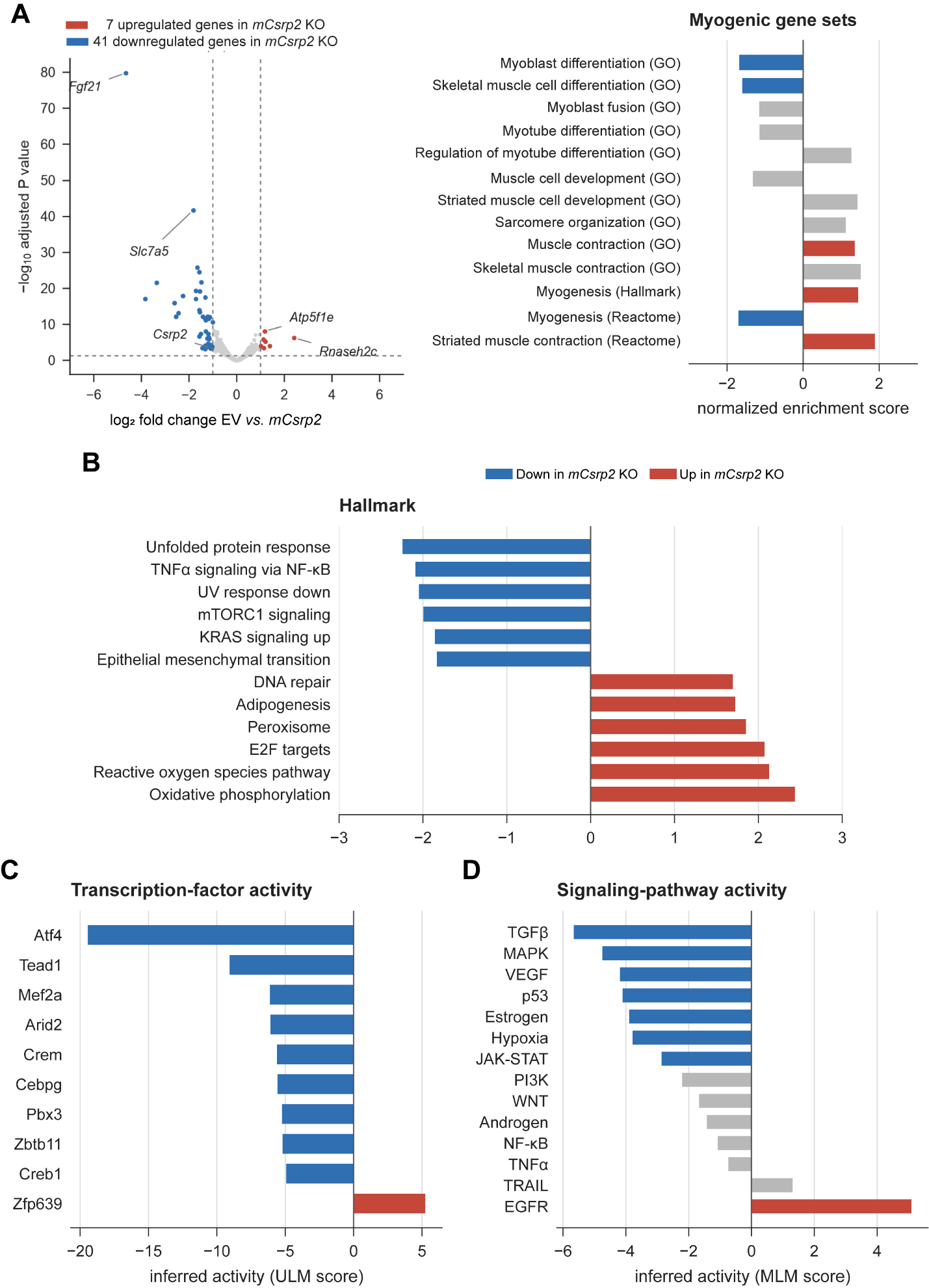

**Supplemental Figure 7. *mCsrp2* depletion alters amino acid metabolism, stress-responsive signaling, and myogenic transcriptional programs in differentiating primary myoblasts.** RNA-seq and functional enrichment analyses comparing differentiating empty-vector (EV) control and *mCsrp2* knockout (KO) primary myoblasts. **(A)** Volcano plot (left) showing differentially expressed genes in *mCsrp2* KO relative to EV control cells. Dashed lines indicate differential expression thresholds. Right, gene set enrichment analysis (GSEA) of myogenesis-associated Gene Ontology (GO). **(B)** Hallmark pathway enrichment analysis showing relevant signatures associated to *mCsrp2* deletion in cells undergoing differentiation. **(C)** Transcription-factor activity inferred using DoRothEA regulons and a univariate linear model (ULM). **(D)** Signaling-pathway activity inferred using PROGENy and a multivariate linear model (MLM). Blue and red bars indicate negative and positive enrichment or inferred activity scores, respectively, in *mCsrp2* KO relative to EV control cells; gray bars indicate nonsignificant changes.

**Supplementary figure 8**

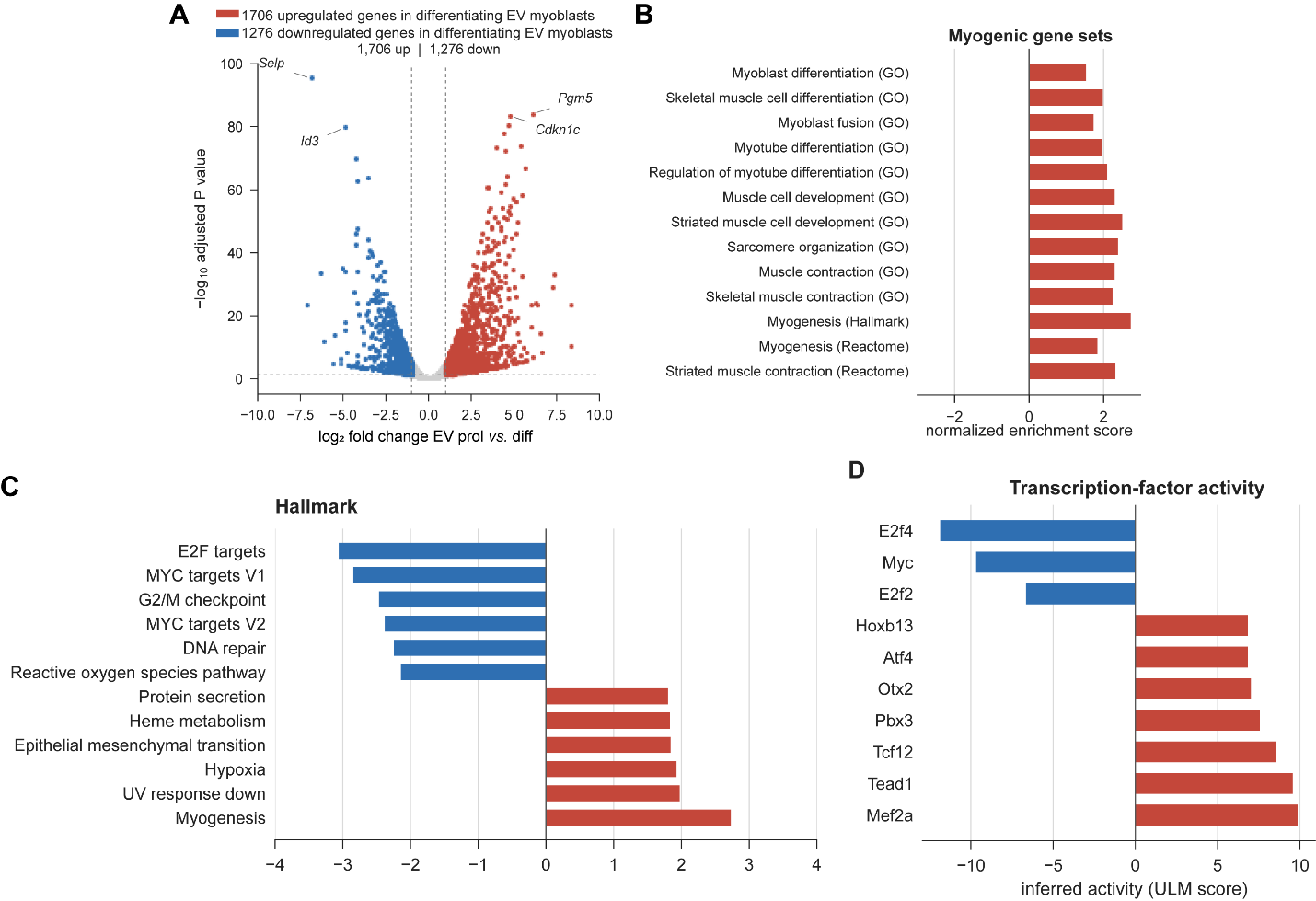

**Supplementary Figure 8. Transcriptomic analyses confirm activation of myogenic differentiation programs in control primary myoblasts.** RNA-seq analyses comparing proliferating and differentiating control empty vector (EV) myoblasts revealed extensive transcriptional remodeling associated with myogenic differentiation. **(A)** Volcano plot showing differentially expressed genes between proliferating and differentiating EV myoblasts, identifying 1,706 upregulated (red) and 1,276 downregulated (blue) genes during differentiation. Representative genes are indicated. Dashed lines denote the differential expression thresholds. **(B)** Gene set enrichment analysis (GSEA) of myogenesis-associated Gene Ontology (GO), Hallmark, and Reactome pathways, showing positive enrichment of myoblast differentiation, myoblast fusion, myotube development, sarcomere organization, and skeletal muscle contraction. **(C)** Hallmark pathway enrichment analysis showing differential changes in relevant pathways. **(D)** Transcription-factor activity inferred using DoRothEA regulons and a univariate linear model (ULM). Positive and negative enrichment or activity scores indicate increased and decreased transcriptional signatures, respectively, during differentiation relative to proliferation.

**Supplementary Figure 9**

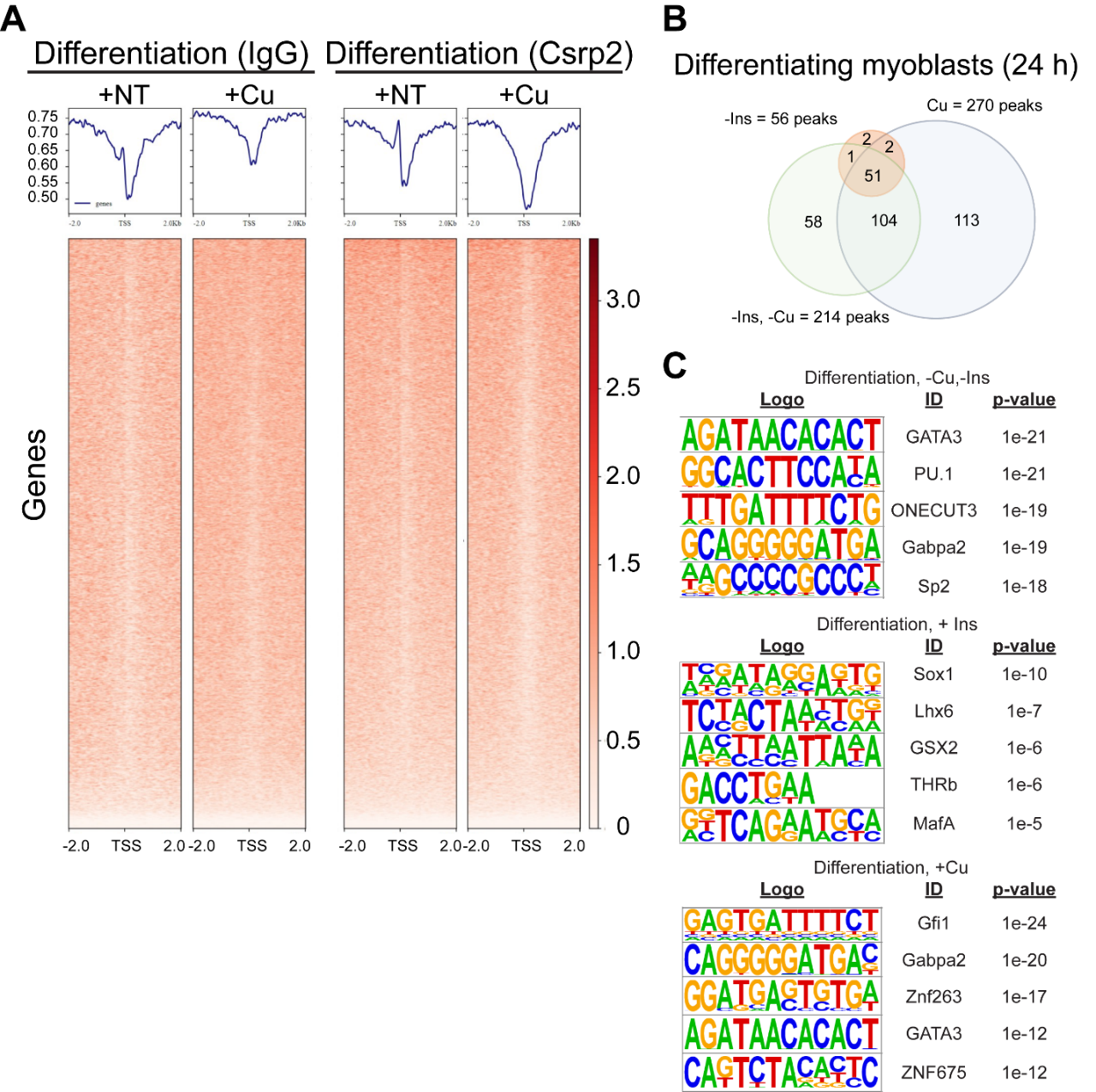

**Supplementary Figure 9. mCSRP2 exhibits reduced chromatin occupancy during myoblast differentiation. (A)** CUT&RUN signal profiles and heatmaps showing mCSRP2 chromatin occupancy around transcription start sites (TSSs) in differentiating primary myoblasts cultured under insulin-containing (+Ins) or Cu-supplemented (+Cu) conditions for 24 h. IgG controls are shown for comparison. Signal intensity is represented by the color scale, and profiles extend ±2 kb from the TSS. **(B)** Venn diagram illustrating the overlap of mCSRP2-associated peaks identified under insulin-containing conditions (56 peaks), in the absence of insulin and Cu supplementation (214 peaks), and following Cu supplementation (270 peaks). A total of 104 peaks were shared between the latter two conditions. **(C)** De novo motif enrichment analysis of mCSRP2-associated genomic regions under the indicated culture conditions. Representative enriched motifs and their corresponding statistical significance are shown. Overall, mCSRP2 exhibited substantially fewer chromatin-associated peaks during differentiation than proliferation, consistent with its reduced expression in differentiating myoblasts.

**Supplementary Table 1. List of primers used in this study.**

| **Primer name** | **5’ Sequence** | **3’ sequence** | **Use** |
| --- | --- | --- | --- |
| *hCsrp2* | GAATTCCCTGTCTGGGGCGGT | CCATGGAAAAAGAGGTGGTACCCAA | cloning into pR-RIBA and pBABE |
| *Csrp2* sgRNA2 | CACCGGTAACATTCTCTCACCTCTC | AAACGAGAGGTGAGAGAATGTTACC | sgRNAs for CRISPR/Cas9 |
| *Csrp2* sgRNA3 | CACCGTCAGCTGTCTCTTCCAGCCC | AAACGGGCTGGAAGAGACAGCTGAC | sgRNAs for CRISPR/Cas9 |
